# Binding is not blocking: chaperonin recognition of huntingtin defines a design logic for anti-aggregation therapeutics

**DOI:** 10.64898/2026.12.24.776701

**Authors:** Korbin Michael Kleczko, Rebecca Chan, Koning Shen, Marie C. Heath, Antonio Limatola, Chengbiao Wu, Leslie Thompson, Lukasz A. Joachimiak, Judith Frydman

## Abstract

Huntington’s Disease (HD) results from a CAG repeat and subsequent polyglutamine repeat expansion in the huntingtin protein (HTT), causing toxic aggregation in neurons. The TRiC/CCT chaperonin suppresses mutant HTT (mHTT) aggregation through its CCT1 subunit, but the molecular basis of this protective interaction remains unclear. Here we map the mHTT-CCT1 binding interface using structure-guided mutagenesis, NMR spectroscopy, and quantitative aggregation assays. We identify a bipartite binding mode: CCT1’s Helix 11 engages the HTT N17 domain, while a polybasic proximal loop binds the expanded polyglutamine tract. Disrupting polyglutamine binding abolishes amyloid suppression despite preserved N17 recognition, revealing that polyglutamine engagement is a critical determinant of chaperone anti-amyloid activity. Leveraging these insights, we engineered ApiCCT1-NβNAC, a chimeric chaperone with an extended polybasic interface that exhibits superior aggregation suppression *in vitro* and restores axonal retrograde endolysosomal transport deficits in HD neurons. Our findings establish the design principles to engineer effective HTT aggregation suppressors and provide a roadmap for developing next-generation protein therapeutics for HD and related polyglutamine diseases.

---

Huntington’s disease (HD) is a neurodegenerative disorder caused by expansion of a CAG trinucleotide repeat in the coding sequence of *HTT*, which translates into an extended polyglutamine (polyQ) tract in the huntingtin protein^1^. Expansion of the polyQ tract above approximately 35 repeats within the N-terminal exon 1 fragment (herein HTTex1) increases its aggregation propensity^2^. Mutant, polyQ-expanded HTTex1 (mHTTex1) is both the species that aggregates most readily and the one most closely tied to neuronal dysfunction.

The polyQ tract determines penetrance and age of onset, with repeat length inversely correlated with age at motor onset^2,3^, and upon aggregation it forms the rigid core of the mature fibril. Solid-state NMR showed the core has β-hairpin-containing β-sheets connected through interdigitating extended glutamine side chains, an architecture shared between mHTTex1 fibrils and simple polyglutamine aggregates despite their very different aggregation behavior^4^. Cryo-electron tomography with subtomogram averaging showed mHTTex1 and polyQ-only aggregates are structurally heterogeneous, with filament morphology consistent with a polyQ core forming extended sheets^5^.

The conformation, oligomerization, aggregation and toxicity of HTTex1 are modulated by the two domains flanking the polyQ^6,7^. The N-terminal 17 residues (N17) form an amphipathic α-helix that drives dimerization and accelerates nucleation through transient helical intermediates^5,8^. Solution NMR assignment of a minimal exon 1 construct showed N17 and a 17-glutamine tract are largely unstructured at neutral pH, whereas conditions stabilizing N17 helicity propagate that helix into the polyQ tract — a plausible mechanism by which N17 governs aggregation^9^. N17 additionally regulates huntingtin localization and is the site of post-translational modifications that shape mHTT conformation, localization and its handling by the proteostasis network^5,10–12^. The C-terminal proline-rich domain (PRD) destabilizes fibrils and favors oligomers^7^. In neurons, both flanking domains act synergistically to engage protective chaperone and degradation pathways^7^. In rat corticostriatal brain slices either flanking region sufficed to generate a neurotoxic conformation, whereas the polyQ tract alone was minimally toxic^7^. Recognition of HTTex1 by any therapeutic agent therefore occurs in a context where the flanking sequences, not the polyQ tract in isolation, determine both conformation and toxicity.

While the large amyloid inclusion is the histological hallmark of HD, proteotoxicity appears to be linked instead to smaller oligomeric and short fibrillar species^13–16^. These aberrant conformers present a challenge for neuronal chaperones and clearance pathways and interfere with multiple cellular processes^16^.

Because aggregation is concentration-dependent, most HD therapeutics in development aim to lower huntingtin levels. Antisense oligonucleotides, splicing modifiers and microRNA-based agents are in clinical development, and several lower mutant huntingtin substantially^17^. Most also lower the wild-type protein, and the long-term consequences of doing so in the adult brain are still unknown. Conditional elimination or global knockout of huntingtin in adult mice produces progressive behavioural deficits, progressive tremors and other neurological issues^15,18,19^. Indeed, the phase 3 trial of the antisense oligonucleotide tominersen was interrupted prematurely because the drug failed to outperform placebo and, at the highest doses, produced worse outcomes^17,20^ and a follow-up study in earlier stage participants and longer times between dosing was also stopped^21^. Ideal therapies should thus likely be directed against the mutant species without substantially affecting the wild-type protein.

An agent that recognizes a proteotoxic huntingtin conformation rather than the functional wild-type protein would act on an orthogonal axis, engaging only the species that misfolds and aggregates while leaving native huntingtin function intact. To develop such agents requires addressing two questions: whether engaging a domain of HTTex1 is sufficient to prevent amyloid formation and toxicity, and whether this can be achieved selectively. Given its role in promoting aggregation, N17 has been the target of choice. Single-domain and single-chain intrabodies and small molecules directed against N17 bind mutant huntingtin and/or reduce its aggregation and toxicity in neuronal and yeast models^22–24^. Yet target engagement has not reliably translated into phenotypic benefit — a discrepancy attributed to the difficulty of choosing the right epitope^25^.

Molecular chaperones, which recognize misfolded proteins can suppress huntingtin aggregation and toxicity through mechanisms that remain poorly understood^26,27^. Strategies that raise chaperone capacity globally — heat shock response inducers, HSF1 activators, including HSP90 inhibitors — have generated encouraging preclinical data^25,28^ but face two distinct problems. First, they perturb cell pathways that are complex and intrinsically pleiotropic^29,30^. Second, the activation pathways themselves deteriorate as HD disease progresses^30,31^. The limitation of chaperone-based therapeutics is therefore specificity and durability rather than potency, which argues for a clearer mechanistic understanding as a prerequisite to optimization. Mechanistic dissection of DNAJB6 illustrates the point: it suppresses primary nucleation of polyglutamine peptides through a serine/threonine-rich surface, and its expression in brain delays aggregation, relieves symptoms and extends lifespan in mice^32,33^.

The subunit-level specificity of the hetero-oligomeric chaperonin TRiC/CCT offers a tractable handle on the HTTex1 recognition problem. Suppression of mutant huntingtin aggregation and toxicity by TRiC maps to a single subunit, CCT1, and the isolated substrate binding CCT1 apical domain (ApiCCT1) retains that activity outside the chaperonin chamber, behaving as a minimal holdase^34,35^. Cryo-electron tomography showed TRiC caps fibril tips through its apical domains while encapsulating smaller oligomers^36^. Exogenously supplied ApiCCT1 crosses into neurons, lowers oligomer levels, and restores axonal transport and trophic support in HD models^37,38^. ApiCCT1 is therefore both a mechanistic probe and a candidate therapeutic scaffold. What it recognizes on HTTex1 has never been mapped.

Here we map the determinants of ApiCCT1 recognition of HTTex1 and find that effective aggregation suppression requires bipartite engagement of both N17 and the polyQ tract. Disrupting the polyQ contact abolishes protection without abolishing binding but the resulting chaperone engages HTTex1 less specifically. Conversely, extending the polyQ-engaging surface by grafting on N-βNAC, the polybasic domain through which chaperone NAC contacts polyQ^39^, yields an improved chaperone. We conclude that productive HTTex1 chaperoning requires a specific bipartite binding engagement and topology across N17 and polyQ rather than simply high-affinity binding. Because binding topology is an engineerable parameter, this work opens a route to improved chaperone-inspired therapeutics for HD.

## Results

### A mutational scan of the CCT1 substrate-binding box defines a contiguous surface required for mHTTex1 aggregation suppression

The CCT1 apical domain suppresses mHTTex1 aggregation, but the surface it uses has never been identified^34,37^. Inspection of the ApiCCT1 substrate-binding box^40^ identified three candidate elements positioned to contact an extended client: helix 10 (H10), helix 11 (H11), and the intervening proximal loop (PL) (Figure 1a). We generated eighteen variants spanning these three elements, substituting alanine or serine singly and in combination (Figure 1b), and assayed them in two previously described^34^ orthogonal readouts of mHTTex1 aggregation. First, purified ApiCCT1 variants were tested for suppression of SDS-insoluble fibril formation *in vitro* by filter trap using wild-type ApiCCT1 as a positive control (Figure 1c). We also tested aggregate remodeling in yeast co-expressing CCT1 variants together with HTT-Q103-GFP (Figure 1f). As described, WT CCT1 overexpression can convert the single large insoluble HTT inclusion into multiple puncta, while the non-suppressing CCT7 subunit control did not (Figure 1g)^34^. Specifically, mutations to surface-facing residues within 308-313 of H11 (herein ApiCCT1-H11), and 319-323 of the PL (herein ApiCCT1-PL) exhibit the most observable deviation from ApiCCT1 activity in assays of aggregation (Figure 1d, e). These residues are located within close proximity along the ApiCCT1 surface (Fig. 1a.ii), suggesting these exposed residues may form an interface which preferentially binds mHTTex1 during the normal function of CCT1. This interface contains an RRxKK polybasic patch resembling that of the nascent polypeptide-associated complex β subunit (β-NAC), which suppresses polyQ aggregation *in vitro* and in cells in a charge-dependent manner^39^. We therefore hypothesized that these basic residues in the PL engage the polyQ tract. These results define a single contiguous binding surface encompassing the polybasic proximal loop (PL) and the two flanking helices (H10 and H11) in CCT1 as important for mHTTex1 aggregation suppression.

**Figure 1.**
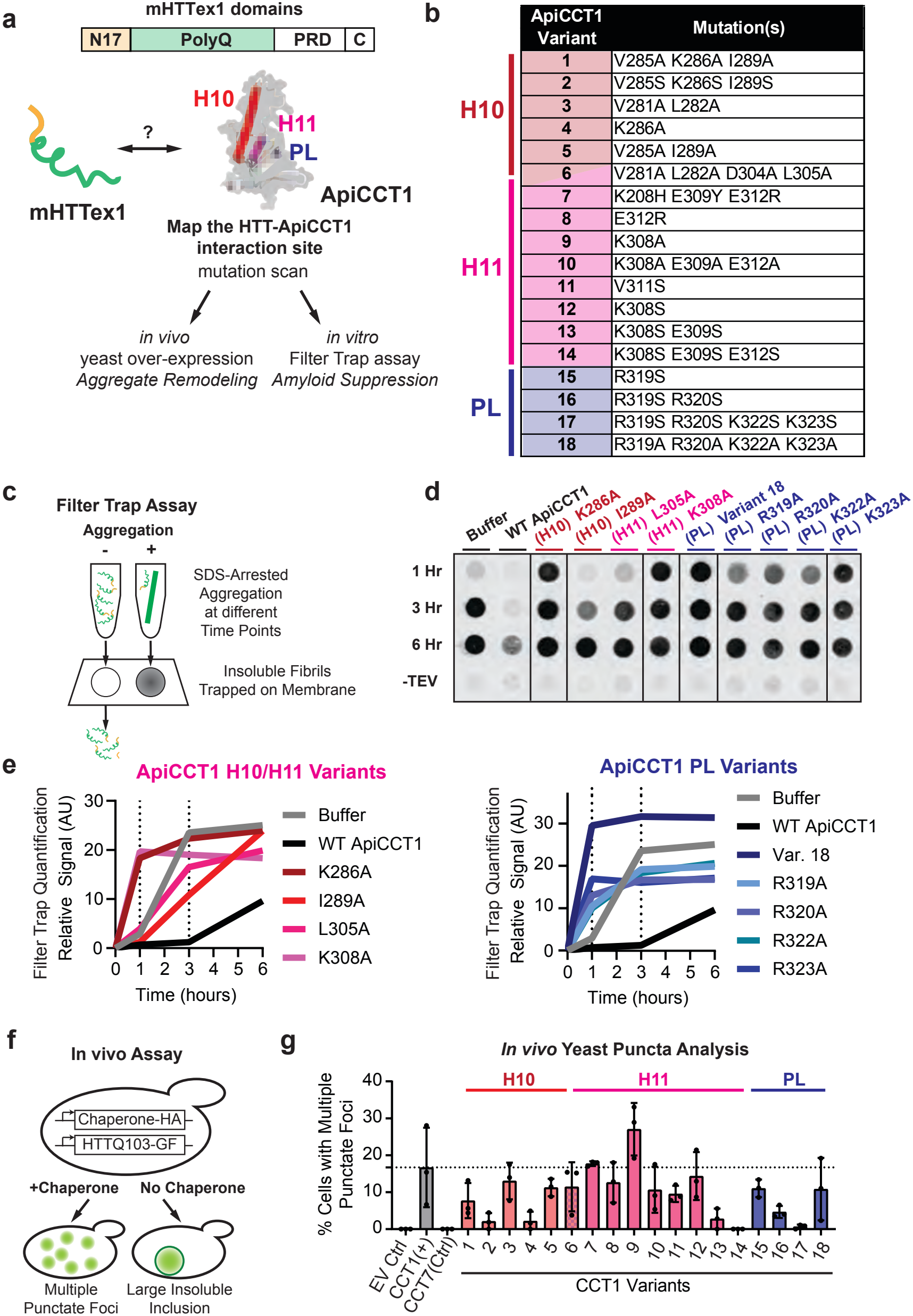
Mutagenesis of the CCT1 substrate-binding box defines a contiguous surface required for mHTTex1 aggregation suppression. **a** HTTex1 comprises N17, the polyQ tract, the proline-rich domain (PRD) and a short C-terminal segment. The ApiCCT1 substrate-binding box presents three candidate contact elements — helix 10 (H10, red), helix 11 (H11, magenta) and the intervening proximal loop (PL, blue) — whose engagement of mHTTex1 was mapped by mutational scanning read out in vivo by aggregate remodelling in yeast and *in vitro* by amyloid suppression. **b** The eighteen ApiCCT1 variants. Variants 1–5 carry substitutions within H10 and variant 6 spans H10 and H11; variants 7–14 are H11-specific; variants 15–18 are PL-specific. Note that the composite variants used in Figures 2–6, ApiCCT1-H11 (K308A/E309A/V311A/E312A) and ApiCCT1-PL (R319S/R320S/K322S/K323S, equivalent to variant 17), were assembled from these scan hits. **c** Principle of the filter trap assay. SDS-soluble monomers and oligomers pass through the membrane; SDS-insoluble fibrils are retained. **d** Representative filter trap of selected single-substitution variants at 1, 3 and 6 h. Aggregation of 3 µM mHTTex1(Q44) was initiated by uTEV3 cleavage of the MBP fusion; the −TEV row is the uncleaved, non-aggregating control. Detection was with ab87840 anti-S tag and an anti-goat 600 nm secondary. Variants with diminished binding are indistinguishable from buffer alone, and PL variant 18 exceeds the buffer control. **e** Quantification of d for H10 and H11 variants (left) and PL variants (right), expressed as relative signal in arbitrary units. Dotted lines mark the 1 and 3 h time points. Full titrations are in Supplementary Figure 1c–f. **f** Yeast aggregate-remodelling assay. Yeast co-express HA-tagged chaperone and HTT-Q103-GFP; an active chaperone converts a single large inclusion into multiple puncta. **g** Percentage of cells with multiple punctate foci for each variant. EV Ctrl, empty vector; CCT1(+), positive control; CCT7(Ctrl), non-suppressing subunit negative control^34^. The dotted line marks the CCT1(+) level. Bars are mean ± s.d. with individual replicates shown.

### ApiCCT1 engages N17 and polyQ through separable elements of one surface

To dissect how the ApiCCT1 interaction surface contributes to mHTTex1 suppression, we generated and purified variants in each element: H10, H11 and the PL (i.e. ApiCCT1-H10, ApiCCT1-H11 and ApiCCT1-PL) and tested them for ability to bind HTTex1. All constructs were purified to homogeneity (Supplementary Figure 1a) and tested for folding (Fig 2a) and stability (Supplementary Figure 2). Circular dichroism spectra of ApiCCT1 WT, ApiCCT1-H10, ApiCCT1-H11 and ApiCCT1-PL at 25°C were superimposable and characteristically α-helical (Figure 2b), as were those of the chimera described below (Supplementary Figure 2a). Thermal unfolding showed all constructs remained folded up to 40 °C, although ApiCCT1-PL was marginally more stable than WT and ApiCCT1-H11 was destabilized relative to wild type at higher temperatures (Supplementary Figure 2b–f).

**Figure 2.**
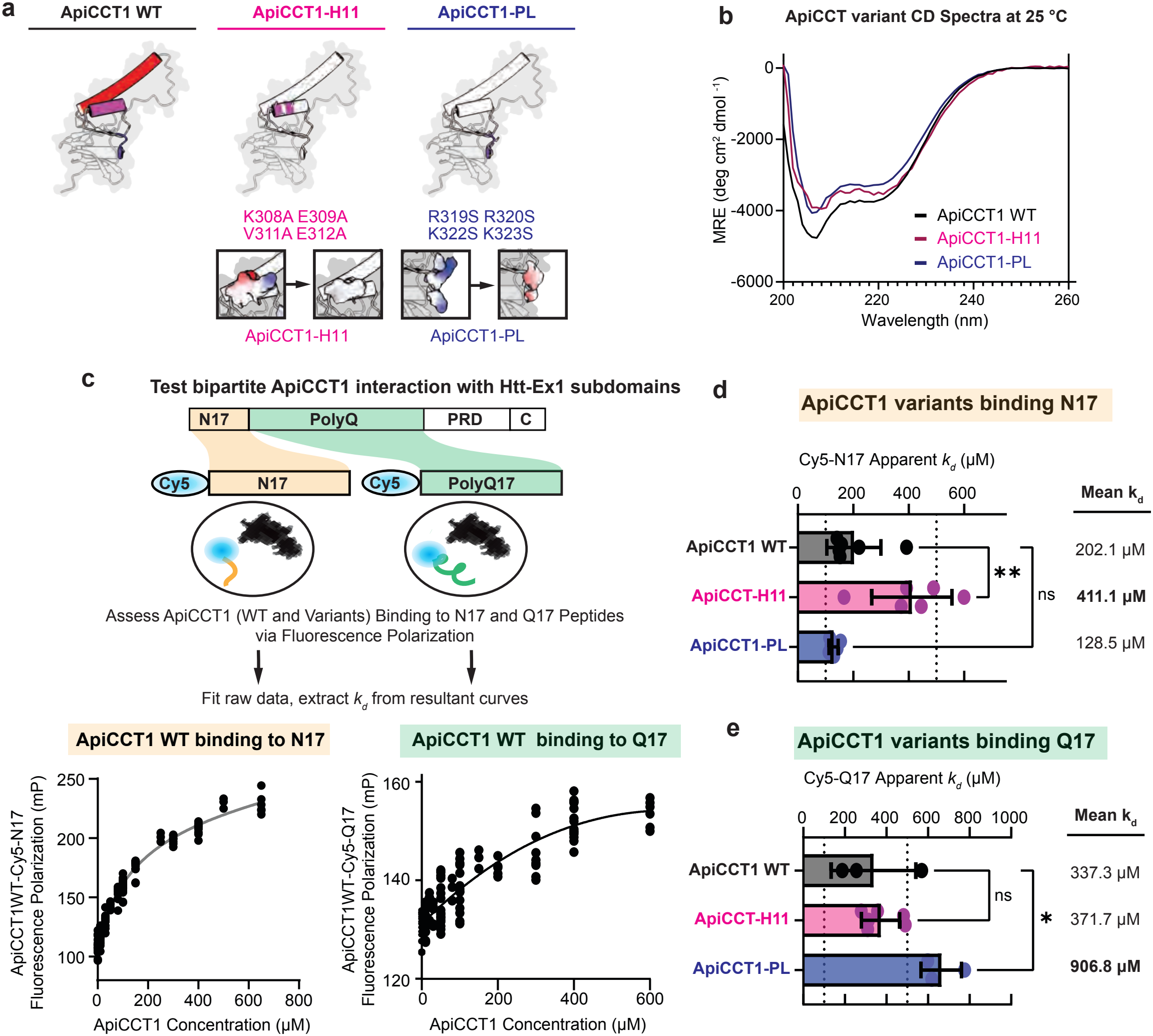
Composite variants uncouple N17 from polyQ recognition without perturbing folding. **a** AlphaFold2 models of ApiCCT1, ApiCCT1-H11 and ApiCCT1-PL^55^. Insets show the surface-charge consequences: H11 substitutions neutralize the charged helical face, and PL substitutions remove the polybasic patch. **b** Circular dichroism spectra at 25 °C. Spectra of the three constructs are superimposable and characteristically α-helical. Spectra for ApiCCT1-H10 and ApiCCT1-NβNAC are in Supplementary Figure 3a. **c** Fluorescence polarization design and representative wild-type data. 1 µM Cy5-N17 or Cy5-Q17 peptide was titrated with ApiCCT1 constructs; raw curves were fitted to extract apparent dissociation constants. Lower panels, wild-type ApiCCT1 binding to Cy5-N17 and Cy5-Q17, all replicate data points shown. **d** Apparent dissociation constants for Cy5-N17. ApiCCT1-H11 binds N17 approximately two-fold less than wild type; ApiCCT1-PL is unchanged. One-way ANOVA F = 23.25, P < 0.0001; ApiCCT1 versus ApiCCT1-H11 P = 0.0095; ApiCCT1 versus ApiCCT1-PL P = 0.5755. Bars are mean ± s.d.; dotted lines mark 100 and 500 µM for reference. **e** Apparent dissociation constants for Cy5-Q17. ApiCCT1-PL binds Q17 approximately three-fold more weakly than wild type; ApiCCT1-H11 is unchanged. One-way ANOVA F = 6.539, P = 0.0176; ApiCCT1 versus ApiCCT1-H11 P = 0.9225; ApiCCT1 versus ApiCCT1-PL P = 0.0283. Because several titrations do not reach saturation within the accessible concentration range (Supplementary Figure 2), values are apparent dissociation constants.

We next tested whether the surface elements in ApiCCT1 bind distinct domains in HTTex1. To this end, we measured their ability to bind peptides containing the N17 domain or a Q17 tract (Figure 2c). Both peptides were labeled using Cy5 and binding assessed by fluorescence polarization. Wild-type ApiCCT1 bound both N17 and Q17, with apparent dissociation constants of 202.1 µM for N17 and 337.3 µM for Q17 — affinities in the range expected for transient chaperone–substrate interactions. These experiments indicate the ApiCCT1 domain directly engages two distinct HTTex1 subdomains. The ApiCCT1 variants lost these interactions distinctly and selectively. Since ApiCCT1-H10 was poorly soluble during purification and did not detectably interact with either N17 or Q17 (Supplementary Fig. 3b), it was not examined further. ApiCCT1-H11 bound N17 approximately two-fold less than wild type (411.1 versus 202.1 µM, p = 0.0095) while its affinity for Q17 was unchanged (371.7 versus 337.3 µM, not significant) (Figure 2d, e). ApiCCT1-PL showed the reciprocal effect: Q17 binding was reduced almost three-fold (906.8 versus 337.3 µM, p = 0.0283), whereas N17 binding was fully retained (and modestly tighter, 128.5 µM, not significant) (Figure 2d, e). H11 therefore contributes principally to N17 recognition and the PL to polyQ recognition, and the two can be uncoupled by mutation. Because several titrations, including all those against Cy5-Q17, do not reach saturation within the accessible concentration range (Supplementary Fig. 3), these values are apparent dissociation constants and are best read as estimates. Of note, H11 in CCT1 is central for TRiC interaction with another substrate, tumor suppressor VHL, where it also recognized an amphipathic alpha helix determinant^41^ consistent with its role in binding N17.

### Structural mapping the ApiCCT1-HTTex1 interaction surface by NMR

To define which HTTex1 residues contact ApiCCT1, we turned to solution NMR, using published chemical shift assignments for a minimal HTTex1(Q17) construct^9^. This minimal Q17 system was fully assigned by transferring peaks from an acidic condition, in which all peaks, including all seventeen glutamines are well dispersed, to a neutral pH. At neutral pH most glutamine resonances cluster and only those immediately following N17, i.e. Gln18-20 are individually resolved. Titrating unlabeled ApiCCT1 into 300 µM 15N-HTTex1(Q17) changed peak positions very little but rather broadened and progressively reduced peak intensities, the signature of intermediate-exchange binding (Fig. 3a). Quantification across the titration showed that the chaperone selectively broadened Leu4, Met8, Phe11, Ser13 and Leu14 (Fig. 3c), identifying the nonpolar residues of N17 as the principal contact site. Mapped onto a helical representation these residues fall on a single face of N17, while the opposing face, including Glu5 and Ala10, was essentially unaffected (Fig. 3e). That the affected residues segregate onto one helical face indicates that N17 adopts a helical conformation when engaged by the chaperone, even though it is largely unstructured in isolation at neutral pH^9^.

**Figure 3.**
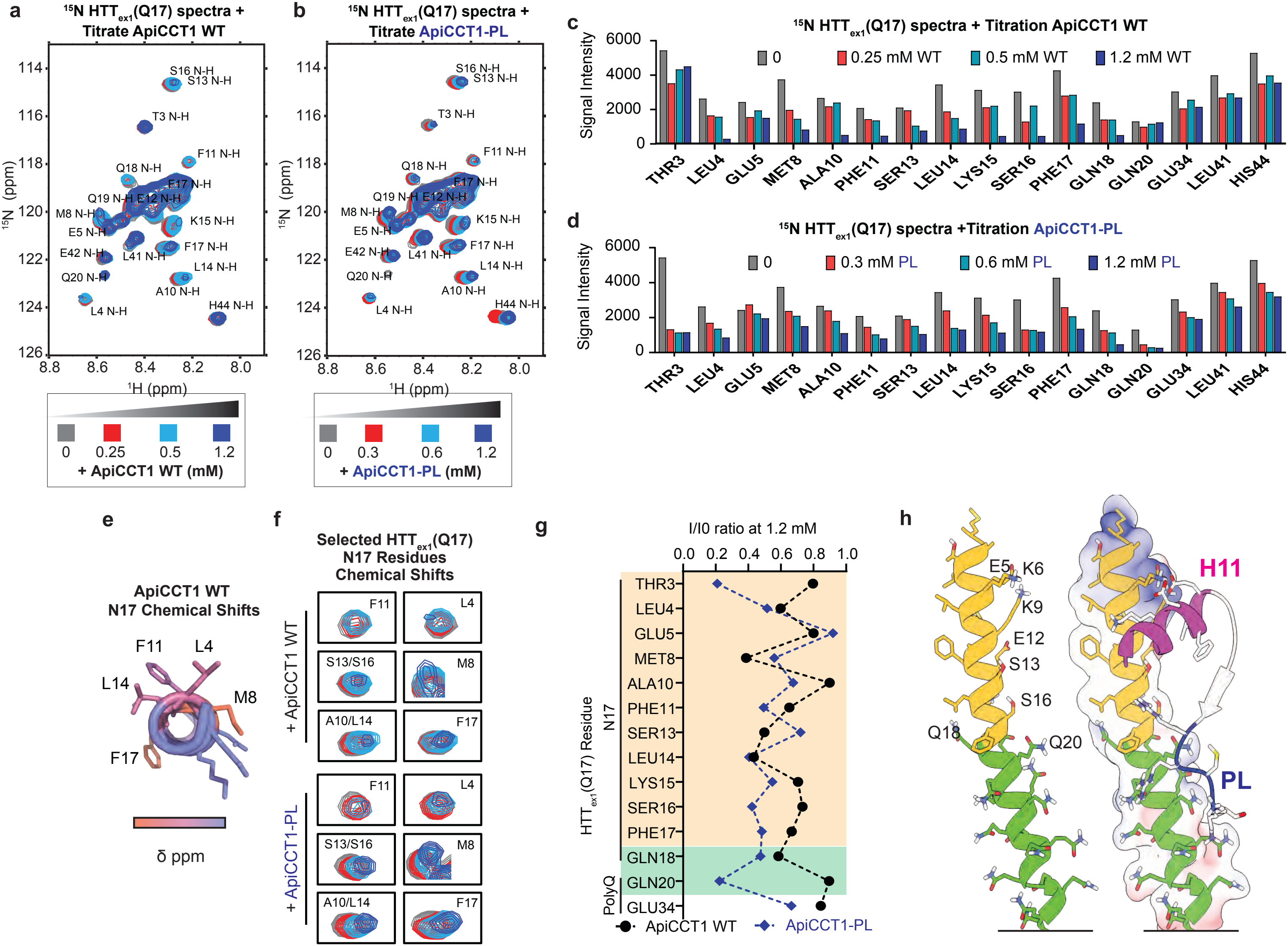
Structural mapping the ApiCCT1-HTTex1 interaction surface by NMR. **a** ¹H–¹⁵N HSQC spectra of 300 µM ¹⁵N-HTTex1(Q17) titrated with unlabeled wild-type ApiCCT1 at 0, 0.25, 0.5 and 1.2 mM. Assignments transferred from BMRB 26965^9^. **b** As in **a**, titrated with ApiCCT1-PL at 0, 0.3, 0.6 and 1.2 mM. **c, d** Peak intensities by residue across the wild-type (**c**) and ApiCCT1-PL (**d**) titrations. **e** Helical representation of N17 coloured by observed chemical shift change. Residues perturbed by wild-type ApiCCT1 cluster on the hydrophobic face. **f** Selected N17 resonances with wild-type ApiCCT1 (upper) and ApiCCT1-PL (lower). ApiCCT1-PL produces chemical shift movements that are absent with wild-type chaperone, indicating an altered binding mode. **g** Intensity ratio (I/I₀) by residue at 1.2 mM chaperone for wild-type ApiCCT1 (black circles) and ApiCCT1-PL (blue diamonds). Shading marks N17 (tan) and polyQ (green); Glu34 lies in the PRD. ApiCCT1-PL attenuates 11 of 14 assignable resonances more strongly than wild type, most markedly at Gln20 and Thr3, while losing attenuation at the wild-type hot spots Met8 and Ser13. Data are from a single titration series. **h** HADDOCK 2.4 model of the HTTex1–ApiCCT1 complex constrained by the NMR data^42^, with N17 in yellow, polyQ in green, H11 in magenta and the PL in blue. The model assumes N17 adopts a helical conformation when bound, which is not its dominant solution conformation^9^; it is shown as an interpretive aid rather than as a determined structure.

Resonances within the polyglutamine tract were modestly perturbed by wild-type chaperone. We next titrated ApiCCT1-PL, which retains N17 binding but has reduced affinity for Q17 and does not suppress amyloid SDS-insoluble aggregation (Fig. 3b, d). Comparison of the signal intensities reveals the central hydrophobic face of N17 responded similar to PL and wild type ApiCCT1 since Leu4, Met8, Phe11 and Leu14 peak intensities were attenuated to a comparable degree, indicating that this anchoring contact is preserved. However, the peaks for polar positions flanking the N17 hydrophobic face and proximal glutamines of the tract were distinctly affected by the PL variant. Attenuation increased markedly at Thr3 and Ser16 and the proximal Gln resonances diverged most of all, with Gln20 far more strongly attenuated by ApiCCT1-PL than by wild-type protein (Fig. 3g). N17 resonances also shifted as well as broadened in this titration (Fig. 3f), which simple loss of occupancy would not produce. Thus, the PL mutation appears to still bind to the hydrophobic face of the N17 helix but changes the positioning of the rest of the HTTex1 chain, as would be expected if the basic residues of the proximal loop control the conformation of the N17-proximal polyglutamine region rather than simply gripping it. The PL loop therefore sets the register of both N17 and polyQ domains bound to ApiCCT1. Consistent with this arrangement, a HADDOCK model constrained by these NMR data places the N17 helix against the alternating charges of H11 with the polyQ tract adjacent to the PL (Fig. 3h)^42^.

### PolyQ engagement is required to block amyloid conversion, not initial self-association

mHTTex1 aggregation is predicted to occur in a stepwise process, beginning with the dimerization of mHTTex1 monomers progressing to aggregates, oligomers and amyloids (Fig. 4a)^43^. Exploiting our CCT1 variants, we therefore determined whether N17 or polyQ binding most significantly contributes to aggregation suppression.

**Figure 4.**
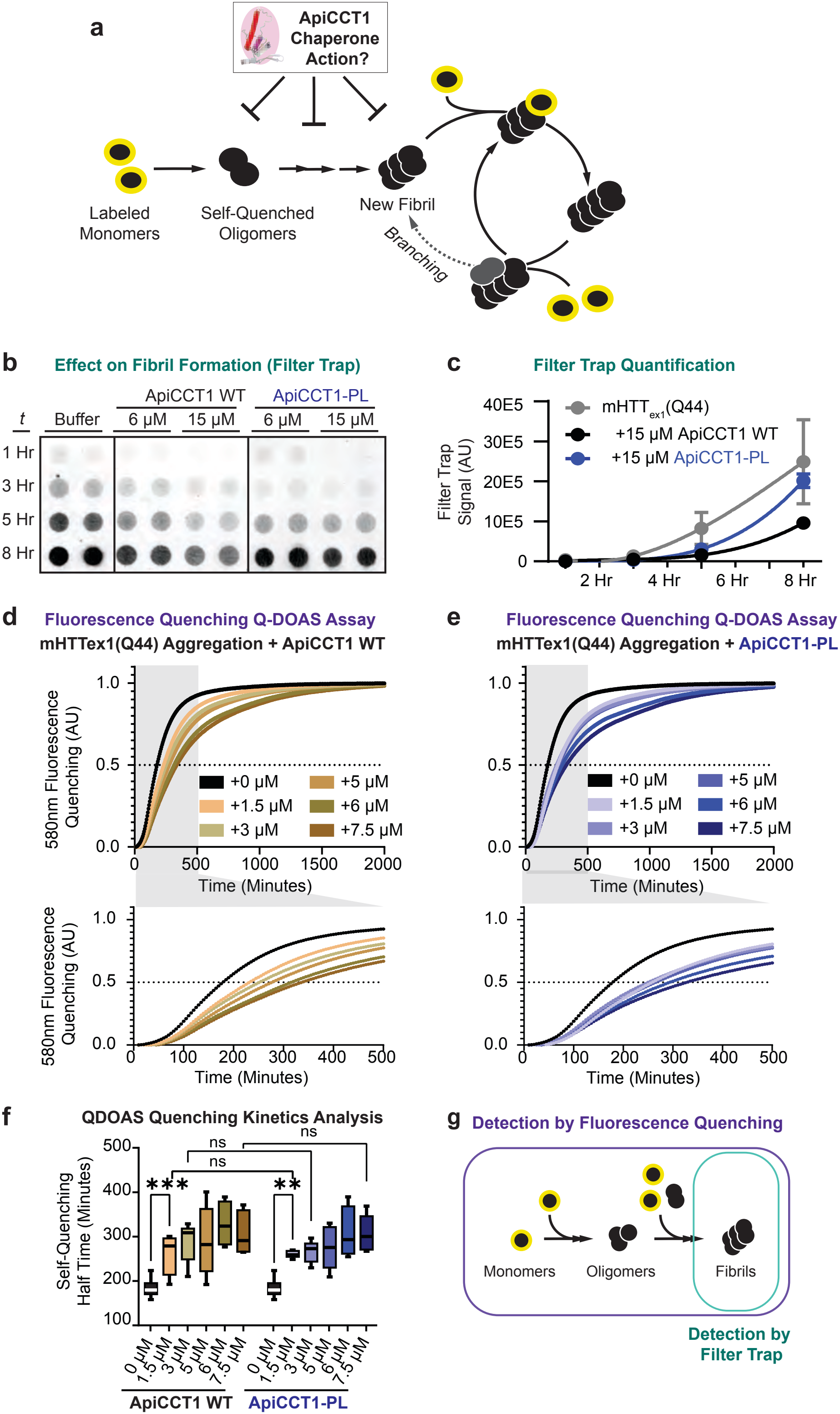
PolyQ engagement is required to block amyloid conversion but not early self-association. **a** The mHTTex1 assembly pathway, indicating the steps at which chaperone action was tested: primary nucleation (k_n_), elongation (k₊), secondary nucleation (k₂) and branching. **b** Representative filter trap comparing 6 and 15 µM wild-type ApiCCT1 and ApiCCT1-PL against 3 µM mHTTex1(Q44) at 1, 3, 5 and 8 h. Detection with mAB5492 anti-HTT and an anti-mouse 800 nm near-infrared secondary, imaged on a LI-COR scanner. Reactions were performed in triplicate; two replicates per condition are shown. **c** Quantified 800 nm filter-trap signal for 15 µM chaperone versus 3 µM mHTTex1(Q44). Wild-type ApiCCT1 reduces fibril signal substantially at 8 h; ApiCCT1-PL only marginally. Mean ± s.d. **d, e** Normalized Q-DOAS traces for 1.5 µM mHTTex1(Q44)-BDP TMR with wild-type ApiCCT1 (**d**) and ApiCCT1-PL (**e**). Lower panels expand the first 500 minutes to show the lag phase. Quadruplicate reactions. **f** Self-quenching half-times derived from d and e. Both constructs delay the half-time dose-dependently, and every comparison between equimolar wild-type and ApiCCT1-PL is non-significant. Two-way ANOVA; P < 0.005, * P < 0.001, ns not significant. Box plots show median, quartiles and range. **g** The two assays report different species: proximity quenching detects self-association from monomers through oligomers to fibrils, whereas the filter trap detects only SDS-insoluble fibrils ^45^.

Filter trap assay experiments^44^ show that ApiCCT1 slows the formation of large and SDS-insoluble mHTTex1(Q44) amyloid aggregates in a concentration-dependent manner (Fig. 4b, c; Supplementary Fig. 1c–e). By contrast, ApiCCT1-PL only marginally reduced mHTTex1(Q44) amyloid formation (Fig. 4b, c). This indicates that polyQ binding is the primary determinant of CCT-mediated suppression of mHTTex1 amyloid aggregation.

To investigate the earlier pre-amyloid steps in the aggregation process, we next used the Quantitative Detection of Oligomers and Aggregate Seeding (Q-DOAS) assay^45^ a proximity quenching assay that tracks early oligomerization events prior to the formation of amyloids (Fig. 4a). ApiCCT1 WT slowed self-quenching oligomerization of mHTTex1(Q44)-BODIPY-TMR in a concentration dependent manner (Fig. 4d). Strikingly, ApiCCT1-PL was equally effective at blocking mHTTex1 oligomerization as wild type. Both ApiCCT1 variants delayed the self-quenching half-time from approximately 190 minutes to 300–330 minutes in a dose-dependent manner, and every comparison between equimolar wild-type and ApiCCT1-PL was non-significant (Figure 4d–f).

These experiments indicate that ApiCCT1 acts as a holdase and preferentially binds to monomers via the hydrophobic surface of the N17 to prevent their entry into the aggregation pathway, introducing a prolonged lag phase when mixed with mHTTex1 monomers. We propose that suppression of mHTTex1 aggregation by ApiCCT1 involves two separable checkpoints: engagement through N17, which is sufficient to slow monomer association and extend the lag phase, and a topology-dependent polyQ contact, which is required to block the conformational conversion to a β-sheet-rich fibril. Consistent with the altered HTTex1 interaction described above, ApiCCT1-PL satisfies the first checkpoint and fails the second.

### Extending the polybasic surface yields a chimeric chaperone with enhanced anti-amyloid activity

The two checkpoint bipartite engagement model predicts that strengthening the polyQ-engaging surface should improve suppression. Because the polybasic N-terminal domain of chaperone βNAC directly suppresses polyQ aggregation^39^, we appended this domain to the ApiCCT1 C-terminus adjacent to the PL, generating the chimera ApiCCT1-NβNAC (Figure 5a). Similar to the other ApiCCT1 constructs, ApiCCT1-NβNAC was correctly folded, with slightly increased helicity attributable to the appended domain (Supplementary Figure 2a, e).

**Figure 5.**
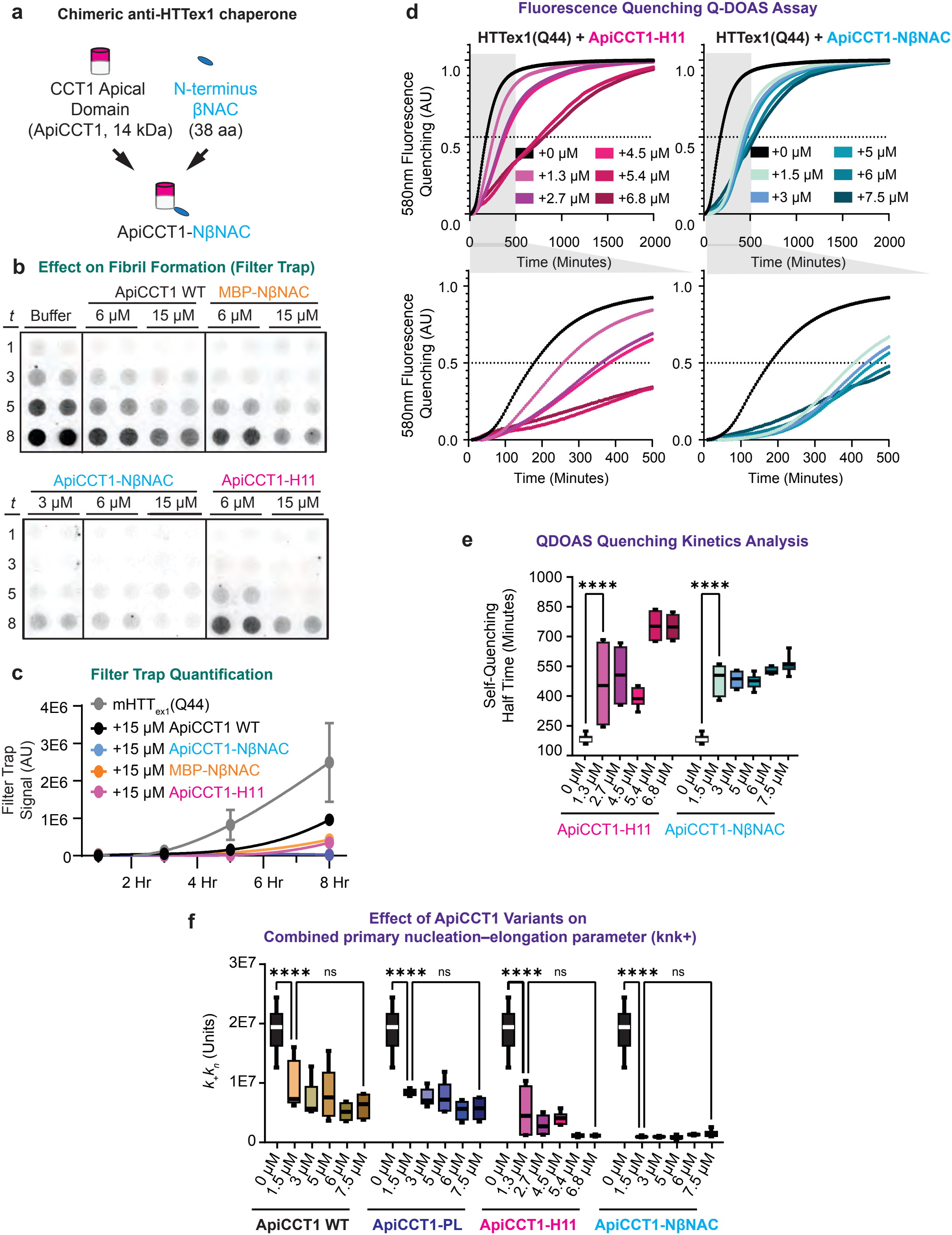
Extending the polybasic surface produces a chimeric chaperone with enhanced anti-amyloid activity. **a** Design of ApiCCT1-NβNAC. The polybasic N-terminal domain of βNAC, through which NAC engages polyQ^39^, was appended to the C-terminus of the CCT1 apical domain adjacent to the proximal loop. **b** Representative filter traps against 3 µM mHTTex1(Q44) for wild-type ApiCCT1 and MBP-NβNAC at 6 and 15 µM (upper), and ApiCCT1-NβNAC at 3, 6 and 15 µM and ApiCCT1-H11 at 6 and 15 µM (lower). Detection as in Figure 4b. The 3 µM ApiCCT1-NβNAC condition is included to show the potency of the chimera. **c** Quantified 800 nm filter-trap signal at 15 µM chaperone. ApiCCT1-NβNAC and ApiCCT1-H11 suppress fibril formation more completely than wild-type ApiCCT1 or MBP-NβNAC alone. Mean ± s.d. **d** Normalized Q-DOAS traces for ApiCCT1-H11 (left) and ApiCCT1-NβNAC (right), with the first 500 minutes expanded below. **e** Self-quenching half-times from **d**. Both constructs delay the half-time markedly. Two-way ANOVA, P < 0.0001. **f** Combined oligomerization and elongation parameter k₊k_n obtained by fitting the Q-DOAS data to a secondary-nucleation-dominated, unseeded model in AmyloFit^46^, for all four constructs. Because k₊k_n is a composite parameter whose interpretation depends on the assumed mechanism, it is presented as support for the half-time analysis rather than as an independent mechanistic assignment. Two-way ANOVA, P < 0.0001, ns not significant.

Filter Trap experiments showed ApiCCT1-NβNAC was the most effective suppressor of amyloid formation tested. At 15 µM it held filter-trap signal near baseline across the entire eight-hour time course (Figure 5b, c; Supplementary Figure 1f). An isolated βNAC domain fused to MBP (MBP-NβNAC) alone suppressed fibril formation comparably to wild-type ApiCCT1 but less effectively than the chimera, indicating that the ApiCCT1 scaffold contributes more than a carrier function — consistent with the chimera retaining the wild-type N17 contact while extending its reach along the polyQ tract. We next used Q-DOAS to assess if ApiCCT1-NβNAC suppressed oligomers and early aggregation events which could not be resolved via the filter trap assay, ApiCCT1-NβNAC delayed the self-quenching half-time approximately fourfold, from about 130 to 490–540 minutes (P < 0.0001) (Figure 5d, e) consistent with reduced oligomer formation.

During purification we observed that ApiCCT1-H11 can weakly self-assemble into higher-order species, and we therefore evaluated whether this property affected aggregation suppression. Despite its somewhat weakened N17 binding it was also a potent suppressor of fibril formation (Figure 5b, c). ApiCCT-H11 also extended the self-quenching half-time up to approximately 770 minutes at 6.8 µM (Figure 5d, e). This is consistent with its intact polybasic loop and unchanged Q17 affinity (Figure 2e), and with the two-checkpoint model: a construct that retains polyQ engagement retains anti-amyloid activity. We speculate that perhaps the weaker N17 engagement is compensated by higher avidity due to oligomerization. Fitting the Q-DOAS kinetics with AmyloFit^46^ showed that every variant reduced k₊kₙ (Figure 5f), the combined oligomerization and elongation parameter. ApiCCT1-NβNAC reduced this parameter essentially to baseline at every concentration tested, while ApiCCT1-H11 reduced it to baseline at higher concentrations.

### In cells, polyQ engagement is required for functional rescue

ApiCCT1 enters cells when supplied exogenously^37,38^, so we asked whether the mechanistic distinctions above translate into cellular activity. The purified ApiCCT1 variants were added to the culture medium of 14A2.6 PC12 cells expressing ponasterone inducible mHTTex1(Q103)-GFP, or to primary cortical neurons from wild-type or BACHD mice expressing the full length HTT protein with a Q97 repeat. After incubation, internalization in PC12 cells was assessed after proteinase K (PK) treatment of the medium to remove surface-bound protein (Figure 6a; Supplementary Figure 4b)^37^.

**Figure 6.**
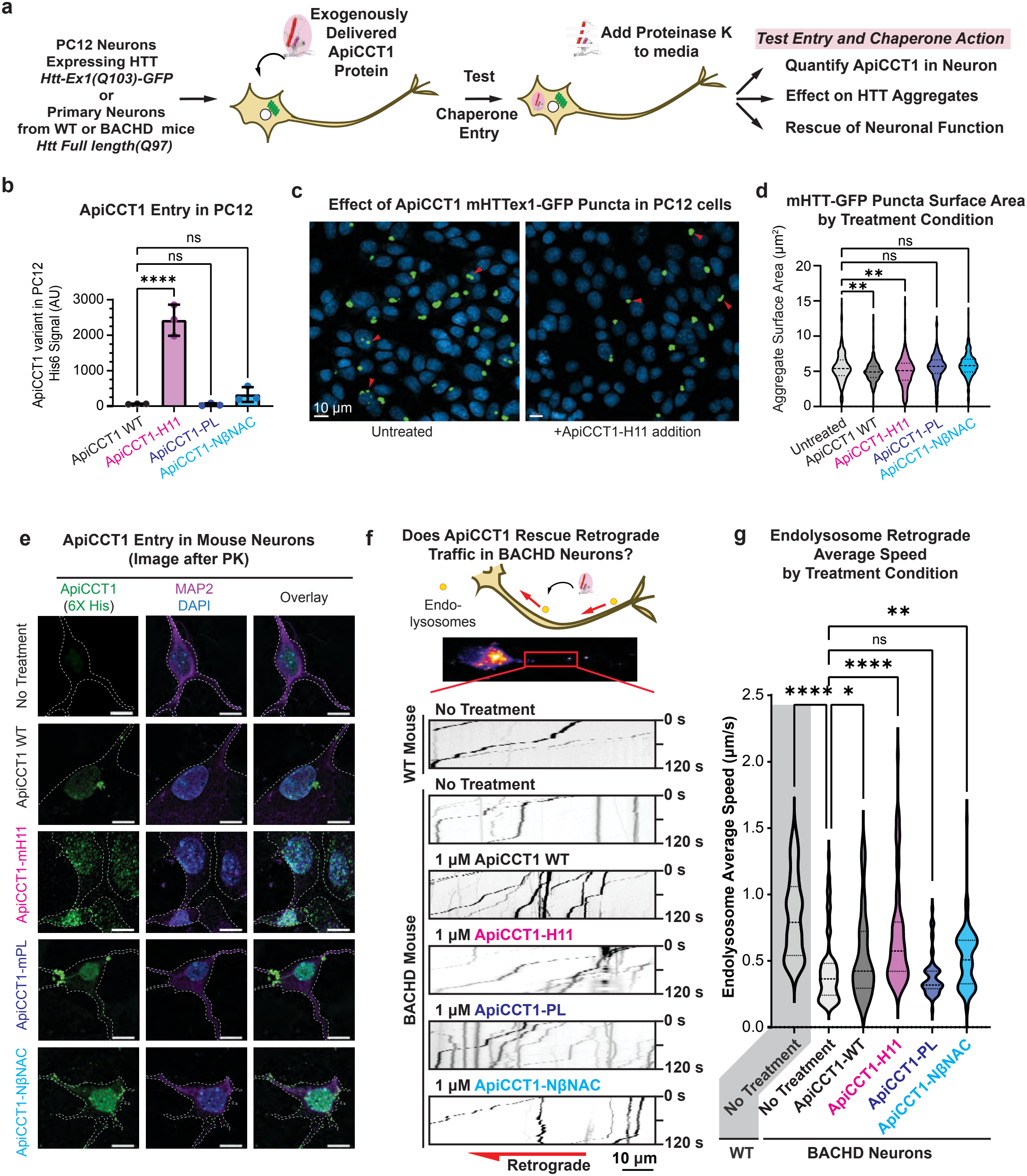
Cellular delivery to HD neurons shows polyQ engagement is required for functional rescue. **a** Experimental design. Purified constructs were added to the medium of 14A2.6 PC12 cells expressing inducible mHTTex1-GFP or of primary cortical neurons from wild-type or BACHD mice. Proteinase K was added to the medium before harvest to remove surface-bound protein, and internalization, aggregate burden and neuronal function were assessed. **b** Internalization into PC12 cells quantified as His6 signal normalized to integrin. Only ApiCCT1-H11 accumulates appreciably. One-way ANOVA F = 66.42, P < 0.0001; P < 0.0001, ns not significant. Mean ± s.d. Source blots in Supplementary Figure 4b. **c** Representative images of mHTTex1-GFP puncta (green) and nuclei (blue) in untreated PC12 cells and after addition of ApiCCT1-H11. Arrowheads mark puncta. Scale bar, 10 µm. **d** mHTT-GFP aggregate surface area by condition. Wild-type ApiCCT1 and ApiCCT1-H11 produce small reductions; ApiCCT1-PL and ApiCCT1-NβNAC do not. One-way ANOVA F = 10.86, P < 0.0001; Untreated versus ApiCCT1 P = 0.0028; Untreated versus ApiCCT1-H11 P = 0.0011; ns not significant. Violin plots show the distribution with median and quartiles. Aggregate counts are in Supplementary Figure 4d. **e** Immunofluorescence of primary neurons after proteinase K treatment, stained for DNA, NeuN, MAP2 and the His6 tag. All constructs give proteinase K-resistant intracellular signal; a vehicle-only control defines the anti-His background. Dashed outlines mark cell boundaries. Scale bars, 10 µm. Complete panels for all four constructs with and without proteinase K are in Supplementary Figures 5 and 6. **f** Representative kymographs of LysoTracker-labeled endolysosomes in neurites of wild-type and BACHD neurons treated with 1 µM chaperone for 24 h. Each replicate represents an individual lysosome. Frames were acquired every 2 s for 120 s. Retrograde direction is indicated. Scale bar, 10 µm. **g** Retrograde endolysosome average speed by condition. BACHD neurons are impaired relative to wild type; wild-type ApiCCT1, ApiCCT1-H11 and ApiCCT1-NβNAC restore transport, whereas ApiCCT1-PL does not. One-way ANOVA F = 36.72, P < 0.0001; * P = 0.0301; P = 0.0026; P < 0.0001; ns not significant. Each measurement is an individual endolysosome, with multiple vesicles sampled per neurite.

In PC12 cells, immunoblot analysis against the ApiCCT1-His6 tag showed uptake differed dramatically among constructs. ApiCCT1-H11 accumulated at much higher levels than wild-type ApiCCT1, ApiCCT1-PL or ApiCCT1-NβNAC, giving a fifty-fold higher His6 signal (Figure 6b; Supplementary Figure 4b). We attribute this to the increased uptake of the oligomeric ApiCCT1-H11. We also examined the effect of ApiCCT1 variants on the formation of large GFP-positive HttEx1 inclusions. As shown previously^37,47^, wild-type ApiCCT1 reduced mHTT-GFP aggregate surface area, as did ApiCCT1-H11, while ApiCCT1-PL and ApiCCT1-NβNAC did not (Figure 6c, d). Only ApiCCT1-H11 significantly reduced puncta number, likely as a result of the higher concentrations reached in these cells (Supplementary Figure 4c, d). Because uptake differs so widely between constructs in this model, aggregate metrics in PC12 cells track delivery rather than intrinsic activity, and we therefore turned to a functional assay in BACHD neurons to test chaperone mediated rescue.

To examine relevant mHTT-linked neuronal phenotypes, we added ApiCCT1 variants to primary neurons from BACHD mice, which exhibit a severe impairment in axonal trafficking and organellar homeostasis^47–50^. Immunofluorescence after proteinase K treatment showed that all four constructs entered NeuN-positive, MAP2-positive neurons and gave proteinase K-resistant intracellular signal (Figure 6e; Supplementary Figures 5 and 6). We assayed as a functional endpoint the retrograde transport of endolysosomes along neurites, which is impaired in BACHD neurons. Untreated BACHD neurons showed markedly reduced retrograde speeds relative to wild type (P < 0.0001) (Figure 6f, 6g). Treatment with 1 µM wild-type ApiCCT1 partially restored transport (P = 0.0301) while ApiCCT1-PL produced no improvement, despite entering neurons as efficiently as the other constructs (Figure 6g; Supplementary Figure 6). Both ApiCCT1-H11 and ApiCCT1-NβNAC strongly restored retrograde traffic (P < 0.0001 and P = 0.0026 respectively). ApiCCT1-PL constitutes a genuine activity-null control: it binds HTTex1, is internalized, and is thermally more stable than wild type, yet it neither blocks amyloid conversion *in vitro* nor restores neuronal function. Functional rescue in neurons therefore tracks with polyQ engagement rather than with uptake or overall affinity for HTTex1.

## Discussion

We determined which contacts allow the ApiCCT1 chaperonin apical domain to prevent huntingtin aggregation, using mutational scanning, fluorescence polarization, solution NMR and assays that report on different species along the assembly pathway, as well as delivery to HD cells and primary neurons. Our findings show ApiCCT1 engages both N17 and polyQ, in two non-equivalent contacts. Disrupting the polybasic loop that contacts polyQ does not abolish huntingtin binding but makes binding less specific, and the resulting complex delays oligomerization yet fails to block amyloid conversion and fails to restore neuronal function. Thus, productive chaperoning requires a defined binding configuration, not merely target engagement. We show that this principle is actionable, yielding one variant with markedly enhanced anti-amyloid activity and another with markedly enhanced cellular delivery.

The major contact between HTTex1 and ApiCCT1 is a localized epitope on the hydrophobic face of N17, while the polybasic proximal loop sets the topological register of the interaction rather than its affinity. Removing the loop in ApiCCT1-PL reduced affinity for the Q17 peptide (906.8 versus 337.3 µM) yet left N17 binding intact and in fact modestly tighter than wild type (128.5 versus 202.1 µM). Critically, NMR shows that the loop deletion leaves the hydrophobic anchor interface between ApiCCT1 and N17 intact whereas the resonances from the polar positions flanking that N17 face and the first proximal glutamines of the tract are affected by the PL mutations, most markedly Thr3, Ser16 and Gln20. Thus, these loop substitutions preserve the central N17-chaperone contact but alter the geometry of the complex. Our data indicates that this change in binding mode leads to failure to prevent formation of insoluble aggregates.

We used two distinct aggregation assays to separate the mechanisms of our chaperone variants. Fluorescence quenching reports the proximity of labeled monomers and registers self-association from its earliest stages, while the filter trap captures only large SDS-resistant amyloid species. Wild-type ApiCCT1 and ApiCCT1-PL are equivalent in suppressing oligomerization but diverge in their ability to suppress amyloid formation. We therefore propose that effective HTTex1 modulation requires a two-pronged molecular effector. First, engagement of HTTex1 through N17 slows monomer association, reduces oligomerization and extends the aggregation lag phase (Figure 7). Second, a polyQ contact is required to prevent conversion of those early species into amyloid, and this step is the one required for functional rescue.

**Figure 7.**
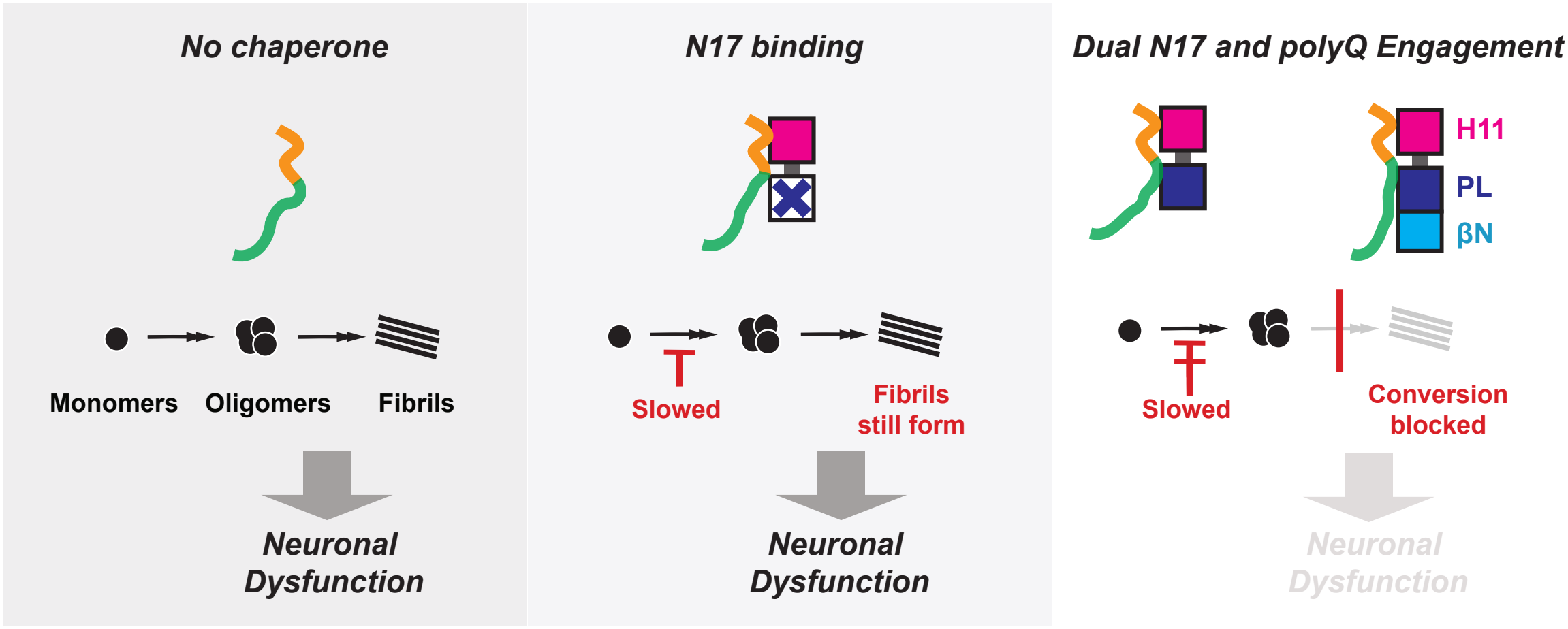
A two-checkpoint model for chaperone suppression of mHTTex1 aggregation. mHTTex1 assembles from monomers through oligomers to fibrils, in the absence and presence of ApiCCT1 variants. Left, in the absence of chaperone, monomers self-associate into oligomers that convert into fibrils yielding neuronal dysfunction. Middle, a chaperone that engages N17 (orange) but cannot engage the polyQ tract (green), represented by ApiCCT1-PL with the proximal loop crossed, slows early self-association but does not prevent conversion, so fibrils still form. Right, chaperones that engage both N17 and polyQ, such as wild-type ApiCCT1 and the chimera ApiCCT1-NβNAC, which carries the additional βNAC polybasic surface, both slow self-association and block conversion of early species into amyloid. Grey arrows denote progression to downstream neuronal dysfunction, faded at right to indicate its suppression. Helix 11 (H11) in magenta, polybasic proximal loop (PL) in dark blue and appended βNAC domain (βN) in cyan. Red T-bars mark inhibited steps.

These results offer a rationale for the inconsistent returns from N17-directed agents, including intrabodies and nanobodies, as they satisfy the first requirement but not the second^22,23,25^. Such agents can bind mutant huntingtin, slow early association and remodel inclusions without preventing the toxic conformational conversion. The corollary is that both N17- and polyQ-directed contacts must be engineered to tune the geometry of mHTTex1 and thus for effective suppression of proteotoxicity (Fig 7). Consistent with this, extending the polyQ-interacting interface in the chimera ApiCCT1-NβNAC strongly suppressed oligomerization and amyloid formation, reduced the fitted nucleation–elongation parameter to baseline, and rescued retrograde endolysosomal transport in primary neurons from BACHD mice.

Our cellular assays support two further conclusions. First, potency upon exogenous addition is delivery-limited, which argues for optimizing delivery strategies: uptake into PC12 cells differs by roughly fifty-fold across variants. Nonetheless, primary neurons internalize all four constructs, with proteinase K-resistant intracellular signal. Second, rescue of retrograde endolysosomal transport tracks with polyQ-binding competence rather than with uptake: ApiCCT1-PL enters neurons as efficiently as the other constructs yet does not restore transport, which makes it a genuine activity-null control.

Our cellular results also argue that inclusion burden is not the ideal efficacy endpoint. This is consistent with a growing body of work indicating that small diffuse aggregate species are toxic while large inclusions that sequester them are protective and improve survival^13,51^. Proteomic dissection showed that soluble oligomers carry a complex interactome enriched in RNA-binding, translation and vesicle-transport factors, whereas inclusions are comparatively inert and associate mainly with quality-control components^16^. Most directly, single-molecule and STED super-resolution imaging in PC12m cells, the model used here, showed that inclusion bodies optically obscure small fibrillar species roughly 100 nm in diameter and up to 1–2 µm long^14^, matching the species that form along the *in vitro* assembly pathway^52^. Imaging in the same system subsequently established that these cytosolic and neuritic fibrils appear only after the inclusion body has reached an advanced stage of growth, indicating that sequestration saturates and is outpaced by continued aggregation, leaving cells exposed to smaller and potentially toxic conformers^15^. Critically for the present work, exogenous delivery of ApiCCT1 WT through the culture medium reduced the aggregation propensity of mutant HTTex1 overall and strongly reduced the occurrence of these late-stage small fibrils^15^. The present work identifies the contacts responsible for that activity, and the species-selectivity reported there predicts precisely what we observe: a chaperone acting on the small fibrillar and oligomeric pool improves neuronal function while leaving diffraction-limited, i.e. large visible, inclusions largely unchanged. That ApiCCT1 rescues the transport deficit is consistent with the processes implicated by the soluble HTTex1 interactome, which include many endomembrane and transport components^16^. Importantly, because ApiCCT1 acts upstream of both oligomerization and fibril maturation but does not disaggregate amyloid fibrils^34,53^, it can reduce monomer flux into both soluble fibrils and large inclusion pools by delaying the saturation of sequestration pathways— but will not release protein from a protective sink.

Taken together, our study proposes a scaffold targeting a toxic conformational state rather than a transcript, orthogonal to current HD strategies. This approach should spare native huntingtin function and is rationally combinable with a lowering agent, reducing synthesis of the mutant protein while raising the kinetic barrier to conformational conversion of what remains. Lowering strategies targeting the Htt1a transcript, the incompletely spliced species that yields the highly aggregation-prone exon 1 protein^54^ should be highly synergistic with a chaperone-like agent that raises the barrier to its conformational conversion. Unlike chaperone strategies that raise global chaperone capacity, engineered chaperone domains with defined recognition of the polyQ and N17 domains provide specificity as well as modular flexibility. Because the polyglutamine-engaging and flanking-domain-engaging elements are physically separable, the scaffold should be retargetable by exchanging the flanking recognition surface while retaining the polybasic module, allowing this strategy to be directed at other polyQ diseases in which comparable tracts are embedded in unrelated sequence contexts.

Several limitations must be addressed for therapies to be developed from this design logic. The ApiCCT1 variants described here are mechanistic probes and a proof of concept for a design principle. The affinities we report are high micromolar, typical of transient chaperone–substrate interactions but orders of magnitude weaker than antibody–antigen binding. It will be important to establish whether higher affinities are desirable, or whether low affinities suffice to prevent toxic conformations without trapping the protein in a dead-end complex. Our functional endpoint is a single transport parameter in one neuronal model, and the stability and cellular delivery of these chaperone domains will require extensive optimization and testing. Nonetheless, our results provide a conceptual roadmap by showing that the productive unit of chaperone action can be smaller than a chaperone and more specific than a hydrophobic surface, and that its specificity is set by an interaction geometry that mutagenesis can define and design can improve.

## Methods

### Purification

uTEV3 protein was expressed and purified as described previously. pMAL-MBP-mHTTex1((Q44))-Cys-6xHis plasmids were constructed as described previously. Proteins were expressed in Rosetta 2(DE3) pLysS competent cells in TB media supplemented with carbenicillin and chloramphenicol. Cultures were grown to an OD of 0.6 and induced with 1 mM IPTG overnight at 16°C. For purification, pellets were resuspended in Htt Lysis Buffer (50 mM HEPES, pH 7.0; 600 mM NaCl; 50 mM imidazole; 1 mM PMSF; 2 mM β-mercaptoethanol; cOmplete™ EDTA-free Protease Inhibitor Cocktail (Roche); 250 units benzonase (Millipore)) and lysed using an Emulsiflex (Avestin). Lysate was cleared for 30 minutes at 21000×g at 4°C and the supernatant was incubated with Ni Sepharose® High Performance (Cytiva); sample was washed with 10 CV Htt Wash Buffer (50 mM HEPES, pH 7.0; 600 mM NaCl; 50 mM imidazole; 2 mM β-mercaptoethanol) before eluting protein with DTT Elution Buffer (50 mM HEPES, pH 7.0; 600 mM NaCl; 500 mM imidazole; 2 mM β-mercaptoethanol). Size exclusion was performed using a HiLoad 16/600 Superdex 200 pg (Cytiva) equilibrated with 50 mM HEPES, pH7.0; 500 mM NaCl; 1 mM β-mercaptoethanol; 10% (v/v) glycerol and elution fractions were pooled and concentrated before LN2 snap-freezing and storage at -80°C.

pET-28a(+)-ApiCCT1(WT)-6xHis was generated as described. pET-28a(+)-ApiCCT1(K308A E309A V311A E312A)-6xHis, pJExpress411-ApiCCT1(R319S R320S K322S K323S)-6xHis, and pMAL-MBP-ApiCCT1(WT)-N-βNAC(AA 1:38)-6xHis were generated using standard techniques and the Gibson Assembly method. pET-28a(+)-ApiCCT1(K288A)-6xHis and pET-28a(+)-MBP-N-βNAC(AA 1:38, K→R)-6xHis were generated for this paper using the services of Twist Bioscience. Proteins were expressed in Rosetta 2(DE3) pLysS competent cells in TB media supplemented with carbenicillin and chloramphenicol (ApiCCT1-PL, MBP-ApiCCT1-NβNAC) or kanamycin and chloramphenicol (ApiCCT1, ApiCCT1-H10, ApiCCT1-H11, MBP-NβNAC). Cultures were grown to an OD of 0.6 and induced with 1 mM IPTG overnight at 16°C. For purification, buffers are pH’d to 6.5 (ApiCCT1mH11, ApiCCT1mH10), 7.0 (MBP-ApiCCT1-NβNAC, MBP-NβNAC), or 8.0 (ApiCCT1, ApiCCT1mPL). Pellets were resuspended in appropriately pH’d Api Lysis Buffer (50 mM PO4; 550 mM NaCl; 50 mM L-glutamic acid; 50 mM imidazole; 1 mM PMSF; 2 mM β-mercaptoethanol; cOmplete™ EDTA-free Protease Inhibitor Cocktail (Roche); 250 units benzonase (Millipore)) and lysed using an Emulsiflex (Avestin). Lysate was cleared for 30 minutes at 21000×g at 4°C and the supernatant was incubated with Ni Sepharose® High Performance (Cytiva); sample was washed with 5 CV Wash Buffer (50 mM PO4; 550 mM NaCl; 50 mM L-glutamic acid; 50 mM imidazole; 2 mM β-mercaptoethanol), 5 CV Wash Buffer with 0.1% (v/v) Triton X-100, 5 CV Wash Buffer with 700 mM NaCl, 5 CV Wash Buffer with 5 mM Mg-ATP, and 5 CV Apical Storage Buffer (50 mM HEPES; 300 mM NaCl; 1 mM β-mercaptoethanol; 10% glycerol) before elution with Apical Nickel Elution Buffer (50 mM HEPES; 300 mM NaCl; 500 mM imidazole 1 mM β-mercaptoethanol; 10% (v/v) glycerol). Size exclusion was immediately performed on ApiCCT1, ApiCCT1mH10, ApiCCT1mH11, ApiCCT1mPL, and MBP-NβNAC using a HiLoad 16/600 Superdex 75 pg (Cytiva) equilibrated with Apical Storage Buffer and elution fractions were pooled and concentrated. Concentrated protein was 0.2 μm filtered before LN2 snap-freezing and storage at -80°C. MBP-ApiCCT1-NβNAC was first brought to 100 μM in Apical Storage Buffer and combined with a final concentration of 2 μM uTEV3 and 2 mM TCEP, covered with mineral oil, and incubated at 4°C overnight. Mineral oil was removed and aggregates were cleared for 30 minutes at 21000×g at 4°C. MBP, uncleaved MBP-ApiCCT1-NβNAC and uTEV3 was removed using Amylose Resin High Flow (NEB) equilibrated with Apical Storage Buffer, pH 7.0. Elution fractions were pooled, concentrated and 0.2 μm filtered before LN2 snap-freezing and storage at -80°C.

The purity of all proteins was confirmed using SDS-PAGE and concentrations were confirmed using the Pierce™ 660nm Protein Assay Reagent (Thermo Scientific).

### BDP TMR maleimide labeling

MBP-mHTTex1(Q44)-Cys-6xHis was diluted in 50 mM HEPES, pH 7.0; 500 mM NaCl; 1 mM TCEP; 10% (v/v) glycerol and heated to RT by allowing the sample to sit out at ambient temperature for 30 minutes. BDP TMR maleimide (Lumiprobe) was resuspended with anhydrous DMSO to a stock concentration of 10000 μM and combined with the RT sample at a 10:1 molar excess of dye to protein. Sample was covered with foil and incubated at RT for 2 hours; the reaction was quenched using a 10:1 molar excess of TCEP to dye and incubated for another hour at RT. Excess dye was removed using a Zeba™ Spin Desalting Column, 7K MWCO (Thermo Scientific) before size exclusion using a HiLoad 16/600 Superdex 200 pg (Cytiva) equilibrated with 50mM HEPES, pH 7.0; 500 mM NaCl; 1mM β-mercaptoethanol; 10% (v/v) glycerol. Elution fractions were pooled and concentrated before determining labeling efficiency and LN2 snap-freezing and storage at -80°C.

### Melting Curves -CD Spectroscopy

Samples used to acquire melting curves were diluted to a final concentration of 30 μM in Apical Storage Buffer, pH 7.2. Samples were placed in a room-temperature quartz crystal cuvette. Temperature scans were performed on an Aviv 62DS spectrometer between 25 and 100°C at three-degree intervals; samples were allowed to equilibrate between temperature changes and measured at 220 nm. Each acquisition was performed in triplicate and the data was averaged to account for potential variability.

Samples for determining the full structural similarity between all mutants were first buffer exchanged into 1X PBS before being placed into a Quartz cuvette. Concentrations were re-verified using Pierce™ 660nm Protein Assay Reagent (Thermo Scientific).

Temperature scans were performed on an Aviv 62DS spectrometer between 25 and 80°C at ten to fifteen-degree intervals and measured between 180 to 260 nm; samples were allowed to equilibrate between temperature changes.

### *In vitro* Aggregation Suppression Assay

Mutant Huntingtin aggregation reactions were performed at concentration 3 μM of mHTTex1(Q44), 1 μM uTEV3 and respective concentrations of purified protein. Aggregation was conducted in 50 mM HEPES, pH 7.2; 50 mM TRIS-HCl, pH 7.2; 0.5 mM EDTA, pH 7.2; 100 mM NaCl; 1 mM TCEP; 3.3% (v/v) glycerol in 1.5 mL Protein LoBind tubes (Eppendorf) and incubated at 30°C. Samples at varied time-points were taken and combined in a 1:1 ratio with a 4% (w/v) SDS, 100 mM DTT solution, boiled for 5 minutes at 95°C, and stored at -20°C. Samples were then filtered through a 0.22 μm cellulose acetate membrane (Sterilitech) backed with gel blotting paper (Whatman) through a constant vacuum and washed with 0.1% (w/v) SDS. Membrane was blocked using 5% (w/v) BSA in 1X PBS (RPI) and probed using 1:5000 (v/v) mAB5492 (Sigma-Aldrich) for the mHTTex1(Q44) PRD or 1:5000 (v/v) ab87840 (Abcam) anti-S tag.

### HTT-BODIPY Quenching assay

The Q-DOAS assay was performed according to the protocol developed in Kleczko and Gestaut, et al. 2026^45^. Mutant Huntingtin aggregation reactions were performed at concentration 1.5 μM of mHTTex1(Q44)-(BDP TMR), 1 μM uTEV3 and respective concentrations of purified protein. Aggregation was conducted in 50 mM HEPES, pH 7.2; 100 mM NaCl; 1 mM TCEP; 3.3% (v/v) glycerol. Samples were transferred into a 384-well black plate with an optically clear polymer bottom (Thermo Scientific) with 70 μL/well and covered with optical tape (Bio-Rad). uTEV3 cleavage of MBP-mHTTex1(Q44)-BODIPY was consistently completed after 30 minutes as verified by SDS-PAGE, thus we controlled for variability in mHTTex1(Q44) fluorescence by normalizing our results to this time point; the resultant curves have been normalized for ease of comparison. Fluorescence (excitation: 535-20 nm, emission: 585-30 nm) was measured using a BMG Omega plate reader (BMG Labtech) incubating samples at 30°C. (Focal Height: 4.7 mm; Flashes per well/cycle: 20; Double Orbital Shaking: 550; Bottom Optic) Fittings were made by transforming the quenched output about the x-axis and using Amylofit to fit the data using provided fitting parameters (Secondary Nucleation Dominated, Unseeded; m_0_: 1.5e-6; k_+_k_n_ initial: 1e7; n_c_ initial: 2; k_+_k_2_ initial: 1e16; n_2_ initial: 3).

### Fluorescence Polarization

Cy5 peptides were ordered from Genscript and resuspended first in DMSO and then in Apical Storage Buffer to a stock concentration of 200 μM peptide. Fluorescence Polarization was performed at a concentration of 1 μM of Cy5 peptide and respective concentrations of purified protein. The assay was conducted in 50 mM HEPES, pH 7.2; 300 mM NaCl; 1 mM TCEP; 10% (v/v) glycerol. Cy5 peptides are sonicated in a water bath for 30 minutes prior to combination and protein serial dilutions are spun at 21000×g for 30 minutes to clear aggregates. Samples were transferred into a 384-well low-volume black flat bottom plate (Corning) with 50 μL/well. Polarization (excitation: 640-10 nm, emission: 680-40 nm) was measured using a BMG Omega plate reader (BMG Labtech) at 30°C, quiescently. (Focal Height: 10.6 mm; Flashes per well/cycle: 200; Top Optic) Protein concentrations were estimated using the known concentration of the titrated protein prior to dilution, then recalculated using a sample from each dilution to ensure accuracy. Deviations from the binding affinity of ApiCCT1 were used to determine whether a construct mutation affected a peptide binding site.

### Nuclear Magnetic Resonance

BL21(DE3) cells containing the HTTex1(Q17) construct cloned into pJExpress411 (DNA2.0) were adapted to M9 minimal media and used to inoculate 1 L of M9 media supplemented with 15N ammonium chloride (Cambridge Isotope Laboratories) in H2O. Cultures were grown to an OD600 of 1.0 and induced with 1 mM IPTG for 4 hours at 37 °C. Cells were harvested by centrifugation at 4000 × g for 20 minutes at 4°C, washed with PBS, flash-frozen in LN2, and stored at -80 °C. Cell pellets were resuspended in Buffer A (50 mM K-HEPES, pH 7.4, 20 mM imidazole, 8 M urea), sonicated three times (50% amplitude, 1s on/1s off for 1 min), and incubated at room temperature for 30 minutes. Lysates were clarified by centrifugation at 12,000 rpm for 45 minutes, and the supernatant was incubated with Ni-Sepharose resin (GE) for 30 minutes at room temperature. The beads were washed sequentially with Buffer A, then with buffer lacking urea (50 mM K-HEPES, pH 7.4, 20 mM imidazole), and finally eluted with 50 mM K-HEPES, pH 7.4, 500 mM imidazole. The eluted protein was dialyzed three times for 3 hours each against 50 mM ammonium formate, pH 3.5, lyophilized, and stored at – 20 °C. NMR spectra were collected at the Stanford Magnetic Resonance Laboratory (SMRL) on an 800 MHz Varian Inova spectrometer with a cryoprobe. 1H –15N HSQC spectra of 300 μM 15N-labeled HTTex1(Q17) were acquired in buffer containing 50 mM K-HEPES (pH 7.5), 150 mM NaCl, 10% glycerol, 150 mM glutamate/arginine, 1 mM DTT, and 10% D2O. Peak assignments for HTTex1(Q17) were transferred from BMRB entry 26965 (doi:10.13018/BMR26965). Titrations with ApiCCT1 and mPL chaperones were performed by diluting 1.2 mM chaperone + 300 μM 15N HTTex1(Q17) with additional 15N HTTex1(Q17) to reach final chaperone concentrations of 0.6 mM and 0.3 mM. All NMR samples were prepared in 250 μL Shigemi tubes. Processing, visualization, and assignment of NMR spectra and quantification of peak intensities were performed using NMRPipe, TOPSPIN 3.1 (Bruker) and SPARKY (UCSF).

### Induction and Harvest of mHTT 14A2.6 PC12 Cells

14A2.6 cells were propagated and induced as described. mHTT(Q103)-eGFP inclusion bodies were induced with 2.5 μM PA and treated with 5 μM of ApiCCT1 variants for 48 hours with no additional treatment over the time course. Three independent experiments were performed for each variant with Proteinase K (PK, New England Biolabs) and two additional without PK to determine uptake of ApiCCT1 variants inside the cells; conditions were modified from Sontag 2013. A cold buffer (10 mM Tris, pH 7.4, 10 mM NaCl, and 1 mM MgCl2) was added to each well with 6 μg/mL of PK added to three out of five experimental replicates in each ApiCCT1 variant condition. After 15 minutes of incubation on ice, PK was inactivated by addition of 500 μg/mL phenylmethylsulfonyl fluoride (PMSF). Cells were collected and spun at 500 x g for 5 minutes, rinsed with 1 mL of PBS and spun again as above. Cells were lysed by adding 200 μL of modified RIPA buffer (50 mM Tris-HCl pH 7.4, 1% NP-40, 0.25% Na-deoxycholate, 150 mM NaCl, 1 mM EDTA) supplemented with one Pierce protease inhibitor mini tablet (Fisher Scientific A32953), 1 mM PMSF, phosphatase inhibitors 2 (Millipore Sigma, P5726) (1:1000) and 3 (Millipore Sigma P0044) (1:1000), 10 μg/mL aprotinin, and 10 μg/mL leupeptin.

### SDS-PAGE of Cell Homogenates

Lysates were sonicated then centrifuged at 16,000 x g for 15 minutes, and 10 μg of total protein each processed for western analysis. Proteins were subjected to SDS-PAGE on a NuPage Novex 4–12% Bis-Tris precast gel (Thermo Fisher NW04125) with MOPS running buffer (Invitrogen NP0001) and transferred onto 0.45 μm nitrocellulose (Bio-Rad, cat # 1620115) membrane. Whole protein was quantified using the revert assay (LI-COR Biosciences 926-11016), and the membrane was blocked with Intercept (TBS) Blocking Buffer (LI-COR biosciences 927-60010) for 1 hour, incubated in primary antibodies overnight, washed three times with TBS-0.1% Tween-20, and incubated for 1 hour in Intercept block supplemented with 0.1% Tween-20 and near-infrared conjugated secondary antibodies. Membranes were imaged on a LI-COR scanner and quantified using Empiria Software (LI-COR). Experiments were performed at least twice with multiple biological replicates. Antibodies for the following antigens were used: Penta His (Qiagen cat# 34660 1:1000), Integrin alpha V (Abcam cat #: ab179475 1:1000).

### Quantitation of Inclusion Bodies

Cells were cultured as above, fixed in 4% paraformaldehyde, permeabilized with 0.1% Triton X-100 in PBS, and nuclei stained with DAPI. Visual counts of inclusion bodies with enhanced GFP (eGFP) expression were performed by using fluorescent microscopy. All cells were counted from six representative fields in two independent experiments for each condition (10× magnification). These were quantified using Imaris Microscopy Image Analysis Software (Oxford Instruments) to count total eGFP positive aggregates normalized to the total number of DAPI positive nuclei. The same images and analysis software were used to assess aggregate surface for each condition.

### BACHD Lysotracker

WT or BACHD E18 cortical neuronal cultures at DIV5-6 (days *in vitro*) were exogenously treated with either vehicle control or chaperone peptides as indicated in Fig 6G (1 µM final concentration) for 24 hrs. The cultures were rinsed and were incubated with Lysotracker (50 nM final concentration, ThermoFisher, cat# L7528) for 30 minutes at 37°C. Live cell imaging of lysosome movement within neurites was carried out using a Leica DMi8 Live Imaging Microscope under a 63× oil objective lens (Zoom 1.6×). The capturing rate was 1 frame every two seconds for a total of 60 frames. Each replicate represents an individual lysosome; replicates were collected from 10-15 neurons from 3-4 embryos of the same genotype. Analysis and quantification of lysosome movement was as previously described.

**Table 1:** Summary of Fluorescence Polarization Affinity Measurements.

| **Peptide:Protein** | **n** | **Apparent *kd* (µM)** | **Standard Error of the Mean** | **Standard Deviation** |
|---|---|---|---|---|
| Cy5-N17:ApiCCT1 WT | 6 | 202.1 | 39.9 | 97.6 |
| Cy5-N17:ApiCCT1-H11 | 6 | **\*\*411.1** | 59.0 | 144.6 |
| Cy5-N17:ApiCCT1-PL | 6 | 128.5 | 6.7 | 16.5 |
| Cy5-Q17:ApiCCT1 WT | 3 | 337.3 | 117.6 | 203.7 |
| Cy5-Q17:ApiCCT1-H11 | 3 | 371.7 | 37.65 | 92.22 |
| Cy5-Q17:ApiCCT1-PL | 4 | **\*906.8** | 56.3 | 97.52 |

Determined by Ordinary One-Way ANOVA. Significance shown is the appropriate N17 or Q17 binding to ApiCCT1 and the protein of interest. Here, “n” refers to the individual experiments with a minimum of 3 replicates which were used to derive the apparent *kd*.
\* p < 0.05
\*\* p < 0.005

**Table 2:** Summary of Circular Dichroism Melting Temperatures and Predicted pIs.

| **Protein** | **MW (kDa)** | **Predicted pI** | ***Tm* (°C)** | **95% CI** |
|---|---|---|---|---|
| ApiCCT1 WT | 19.169 | 7.00 | 50.74 | 49.56 to 51.91 |
| ApiCCT1-H11 | 21.387 | 7.67 | 41.87 | 41.58 to 42.16 |
| ApiCCT1-PL | 18.949 | 5.86 | 53.33 | 52.53 to 54.12 |

**Table 3:**
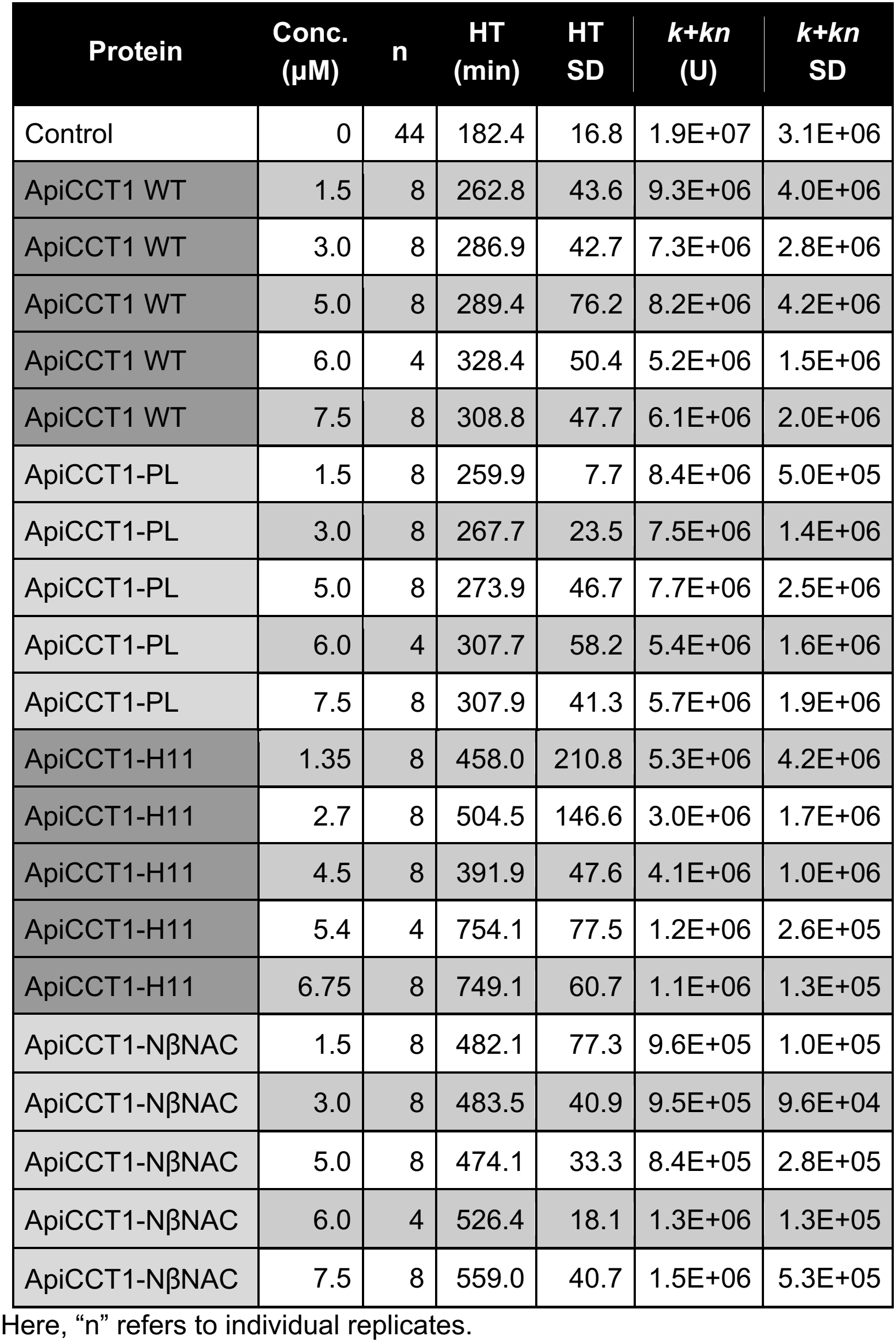
Summary of Q-DOAS Amylofit Kinetic Values.

| **Protein** | **Conc. (µM)** | **n** | **HT (min)** | **HT SD** | ***k+kn* (U)** | ***k+kn* SD** |
|---|---|---|---|---|---|---|
| Control | 0 | 44 | 182.4 | 16.8 | 1.9E+07 | 3.1E+06 |
| ApiCCT1 WT | 1.5 | 8 | 262.8 | 43.6 | 9.3E+06 | 4.0E+06 |
| ApiCCT1 WT | 3.0 | 8 | 286.9 | 42.7 | 7.3E+06 | 2.8E+06 |
| ApiCCT1 WT | 5.0 | 8 | 289.4 | 76.2 | 8.2E+06 | 4.2E+06 |
| ApiCCT1 WT | 6.0 | 4 | 328.4 | 50.4 | 5.2E+06 | 1.5E+06 |
| ApiCCT1 WT | 7.5 | 8 | 308.8 | 47.7 | 6.1E+06 | 2.0E+06 |
| ApiCCT1-PL | 1.5 | 8 | 259.9 | 7.7 | 8.4E+06 | 5.0E+05 |
| ApiCCT1-PL | 3.0 | 8 | 267.7 | 23.5 | 7.5E+06 | 1.4E+06 |
| ApiCCT1-PL | 5.0 | 8 | 273.9 | 46.7 | 7.7E+06 | 2.5E+06 |
| ApiCCT1-PL | 6.0 | 4 | 307.7 | 58.2 | 5.4E+06 | 1.6E+06 |
| ApiCCT1-PL | 7.5 | 8 | 307.9 | 41.3 | 5.7E+06 | 1.9E+06 |
| ApiCCT1-H11 | 1.35 | 8 | 458.0 | 210.8 | 5.3E+06 | 4.2E+06 |
| ApiCCT1-H11 | 2.7 | 8 | 504.5 | 146.6 | 3.0E+06 | 1.7E+06 |
| ApiCCT1-H11 | 4.5 | 8 | 391.9 | 47.6 | 4.1E+06 | 1.0E+06 |
| ApiCCT1-H11 | 5.4 | 4 | 754.1 | 77.5 | 1.2E+06 | 2.6E+05 |
| ApiCCT1-H11 | 6.75 | 8 | 749.1 | 60.7 | 1.1E+06 | 1.3E+05 |
| ApiCCT1-NβNAC | 1.5 | 8 | 482.1 | 77.3 | 9.6E+05 | 1.0E+05 |
| ApiCCT1-NβNAC | 3.0 | 8 | 483.5 | 40.9 | 9.5E+05 | 9.6E+04 |
| ApiCCT1-NβNAC | 5.0 | 8 | 474.1 | 33.3 | 8.4E+05 | 2.8E+05 |
| ApiCCT1-NβNAC | 6.0 | 4 | 526.4 | 18.1 | 1.3E+06 | 1.3E+05 |
| ApiCCT1-NβNAC | 7.5 | 8 | 559.0 | 40.7 | 1.5E+06 | 5.3E+05 |

Here, “n” refers to individual replicates.

**Table 4:** Summary of Lysotracker Kinetic Measurements.

| **Condition** | **Neuron** | **n** | **Lysosome Avg. Speed (µm/s)** | **L.A.S.<br>SD** | **L.A.S.<br>SEM** |
|---|---|---|---|---|---|
| Vehicle | WT | 58 | 0.8349 | 0.3047 | 0.0400 |
| Vehicle | BACHD | 418 | 0.4238 | 0.2511 | 0.0123 |
| ApiCCT1 | BACHD | 56 | 0.5273 | 0.3155 | 0.0422 |
| ApiCCT1-PL | BACHD | 67 | 0.3786 | 0.1494 | 0.0183 |
| ApiCCT1-H11 | BACHD | 88 | 0.6805 | 0.3754 | 0.0400 |
| ApiCCT1-NβNAC | BACHD | 117 | 0.5203 | 0.2111 | 0.0195 |

Here, “n” refers to individual lysosomes tracked in 10-15 neurons from 3-4 embryos of the same genotype.

**Table 5:** Descriptive Statistics of Lysotracker Measurements.

| **Condition** | **Neuron** | **Min. (µm/s)** | **25th Perc. (µm/s)** | **Median (µm/s)** | **75th Perc. (µm/s)** | **Max. (µm/s)** |
|---|---|---|---|---|---|---|
| Vehicle | WT | 0.4341 | 0.5405 | 0.7907 | 1.060 | 1.476 |
| Vehicle | BACHD | 0.1538 | 0.2412 | 0.3644 | 0.4817 | 1.312 |
| ApiCCT1 | BACHD | 0.1511 | 0.2942 | 0.4229 | 0.7226 | 1.375 |
| ApiCCT1-PL | BACHD | 0.1292 | 0.2908 | 0.3173 | 0.4231 | 0.894 |
| ApiCCT1-H11 | BACHD | 0.2719 | 0.4220 | 0.5740 | 0.7922 | 2.050 |
| ApiCCT1-NβNAC | BACHD | 0.1533 | 0.3280 | 0.5076 | 0.6560 | 1.567 |

## Ethics statement

All experiments involving the use of laboratory animals have been approved by the Institutional Animal Care and Use Committee of University of California San Diego (Protocol# S15159). Surgical and animal procedures were carried out strictly following the NIH Guide for the Care and Use of Laboratory Animals

## Data availability

All data for this study was deposited in Zenodo DOI 10.5281/zenodo.21909691

## Code availability

Only commercially and publicly available code has been used. No new code has been generated for this publication.

## Acknowledgments

We thank Luis Esquives and Piere Rodriguez for help and advice for Circular Dichroism analyses, Stephen Tam and Christoph Spiess for the initial analyses of CCT1 apical domain function and HTT interactions and members of the Frydman lab for useful discussions. We thank Dr. Corey Liu for aiding in NMR data collection. This research was funded by the NIH grants NS092525 (to JF, LMT), and GM074074 (to JF) and NS116872 (to LMT). KMK was partially supported by NIH/NIGMS award T32GM007276, KS was supported by an NSF Graduate Fellowship and a Stanford Graduate Fellowship.

## Author contributions

K.S., R.C., L.J., K.M.K., and J.F. conceived and designed the project. K.M.K. C.W., L.M.T. M.C.H., K.S., R.C., L.J., and J.F. contributed to experimental design. K.M.K., R.C., and K.S. carried out protein expression and purification. K.M.K. and R.C. fluorescence polarization experiments. K.M.K., KS and R.C. carried out aggregation assays (Q-DOAS and filter trap). L.J., K.S., R.C. and A.L. carried out NMR experiments and interpretation, L.J. carried out modeling. L.M.T., M.C.H., and C.W. carried out neuronal delivery and functional analyses experiments; K.M.K. and J.F. wrote the paper with input from the other authors.

## Legends to Supplemental Figures

**Supplementary Figure 1.**
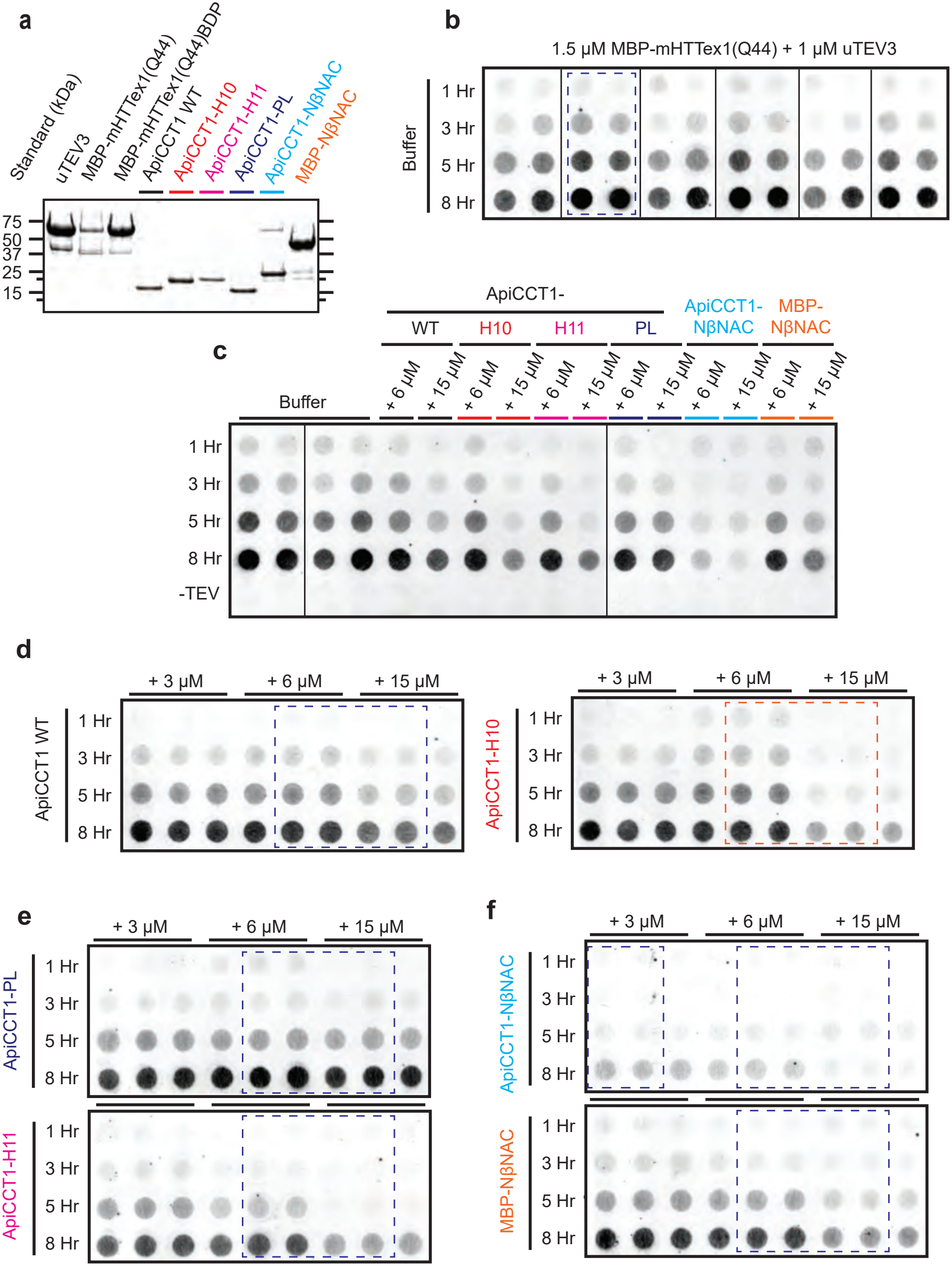
Construct purity and complete filter trap datasets. **a** Coomassie-stained 4–20% SDS-PAGE of all purified proteins at 5 µM, showing uTEV3, MBP-mHTTex1(Q44) with and without BDP TMR label, the four ApiCCT1 variants, ApiCCT1-NβNAC and MBP-NβNAC. **b** Filter trap of 1.5 µM MBP-mHTTex1(Q44) with 1 µM uTEV3 in buffer alone, showing the intrinsic run-to-run variability of mHTTex1 aggregation. **c** All constructs at 6 and 15 µM assayed side by side to permit comparison within a single acquisition, with the −TEV control. **d–f** Individual filter traps in technical triplicate at 3, 6 and 15 µM for ApiCCT1 and ApiCCT1-H10 (d), ApiCCT1-PL and ApiCCT1-H11 (e), and ApiCCT1-NβNAC and MBP-NβNAC (f). Detection with mAB5492 anti-HTT and an anti-mouse 800 nm secondary; images were acquired simultaneously and separated for clarity. Boxed replicates indicate which panels appear in the main figures.

**Supplementary Figure 2.**
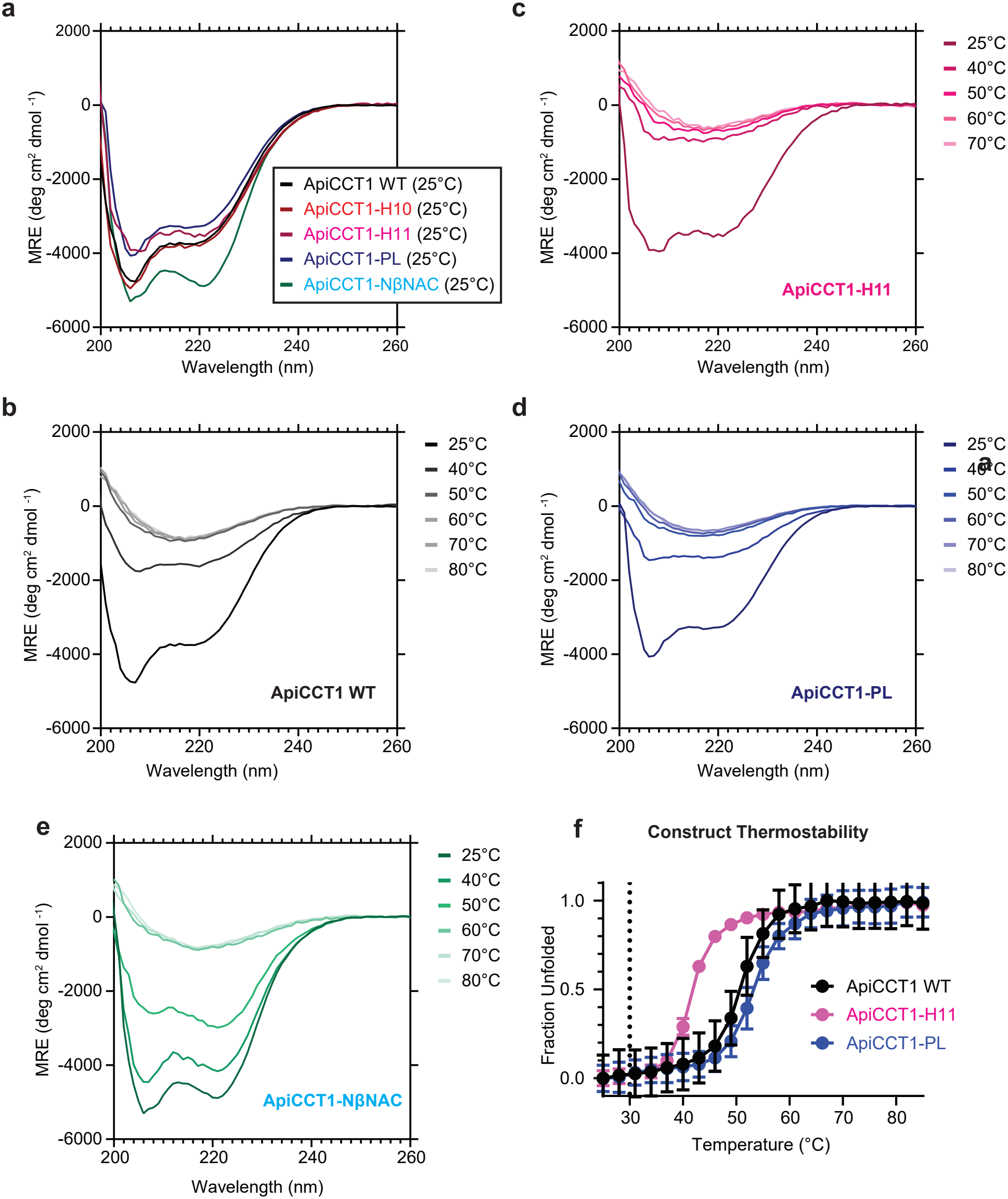
Circular dichroism spectra and thermal stability of all constructs. **a** Overlaid spectra of all five ApiCCT1-derived constructs at 25 °C. All are α-helical and closely similar; ApiCCT1-NβNAC shows increased helical signal attributable to the appended domain. **b, d–f** Temperature series from 25 to 80 °C for ApiCCT1 (b), ApiCCT1-H11 (d), ApiCCT1-PL (e) and ApiCCT1-NβNAC (f). **g** Fraction unfolded from the 220 nm signal. The dotted line marks 30 °C, the temperature of all *in vitro* aggregation experiments, at which every construct is fully folded. ApiCCT1-H11 is destabilized relative to wild type (melting temperature approximately 42 versus 50 °C) whereas ApiCCT1-PL is marginally more stable (approximately 54 °C); one-way ANOVA F = 173.8, P < 0.0001; ApiCCT1 versus ApiCCT1-H11 P < 0.0001; ApiCCT1 versus ApiCCT1-PL P = 0.0034. Mean ± s.d. of triplicate acquisitions.

**Supplementary Figure 3.**
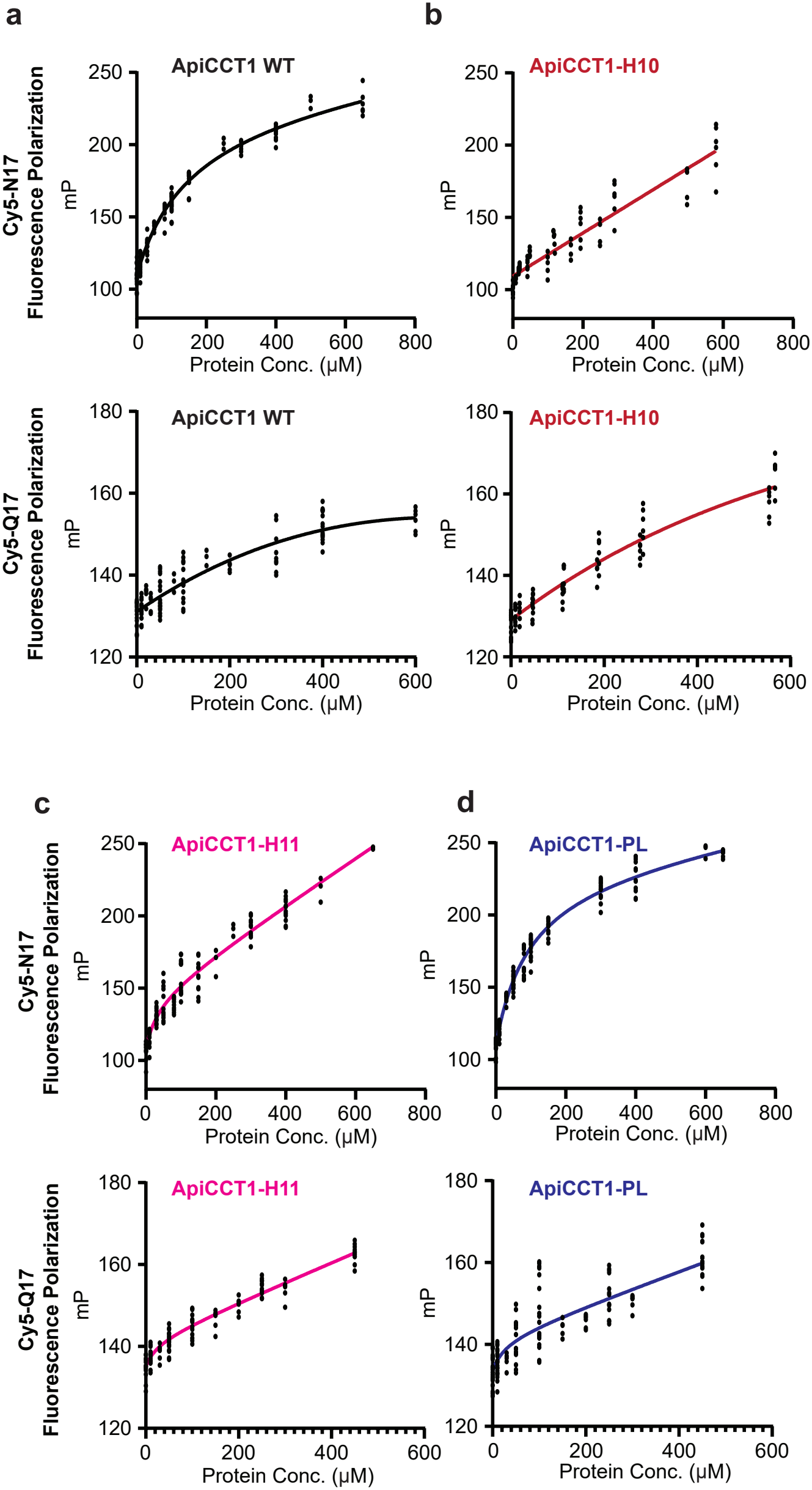
Complete fluorescence polarization datasets. **a–d** All replicate data points and fitted curves for Cy5-N17 (upper) and Cy5-Q17 (lower) binding by ApiCCT1 (a), ApiCCT1-H10 (b), ApiCCT1-H11 (c) and ApiCCT1-PL (d). Apparent dissociation constants reported in Figure 2d, e were obtained by fitting replicates individually rather than from a single global fit. Note that ApiCCT1-H10 shows no saturable binding to either peptide, and that the Cy5-Q17 titrations do not reach saturation within the accessible concentration range.

**Supplementary Figure 4.**
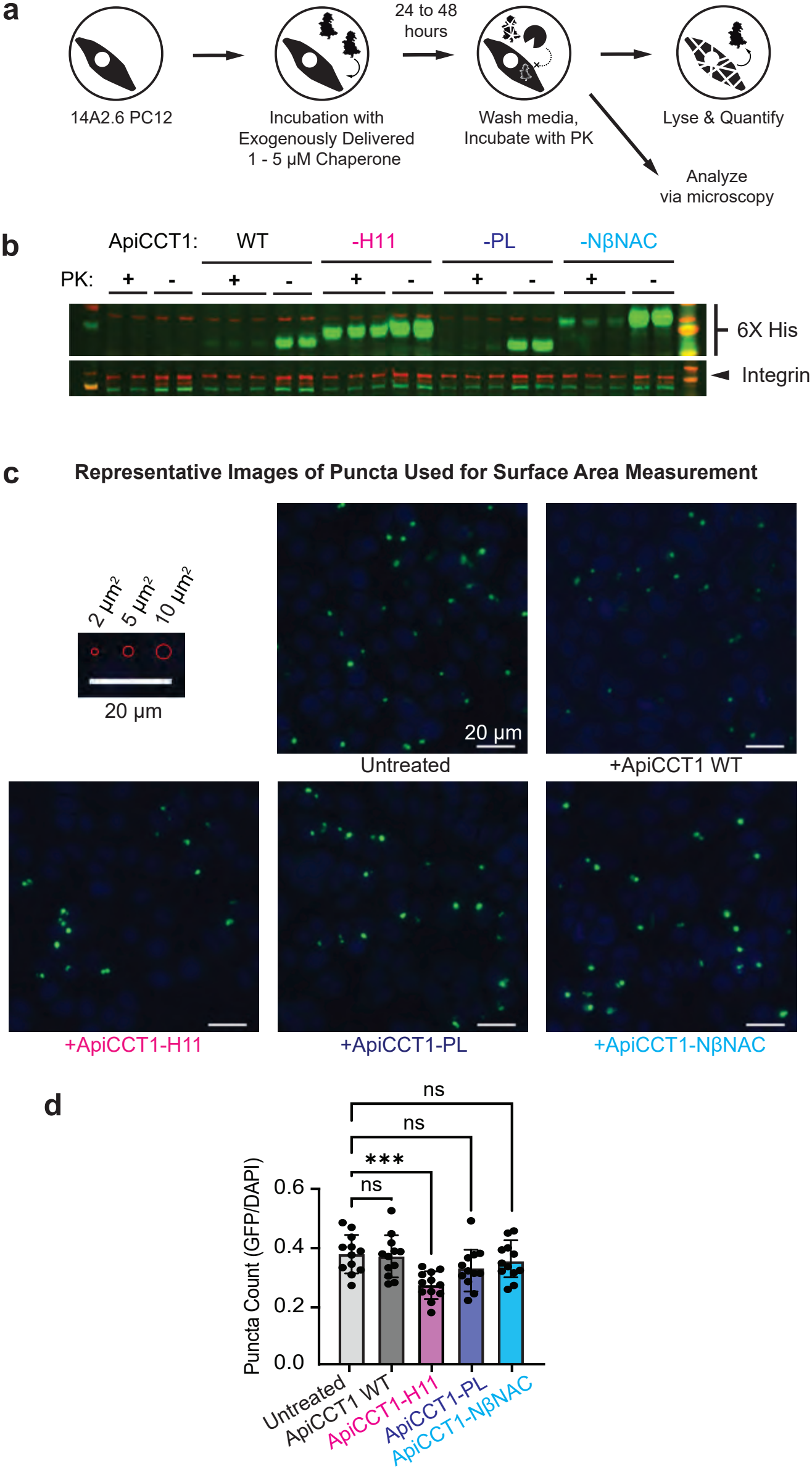
Internalization into PC12 cells and aggregate counts. **a** Workflow for exogenous delivery to 14A2.6 PC12 cells and primary neurons. **b** Western blot of PC12 lysates with and without proteinase K treatment, probed for the His6 tag and for integrin as a loading and surface control. Quantification is in Figure 6b. **c** Representative images of mHTT-GFP puncta used for surface-area measurement, with 2, 5 and 10 µm² calibration markers. Scale bars, 20 µm. **d** mHTT-GFP puncta counts normalized to DAPI-positive nuclei. Only ApiCCT1-H11 significantly reduces aggregate number. One-way ANOVA; * P < 0.001, ns not significant. Mean ± s.d. with individual fields shown.

**Supplementary Figure 5.**
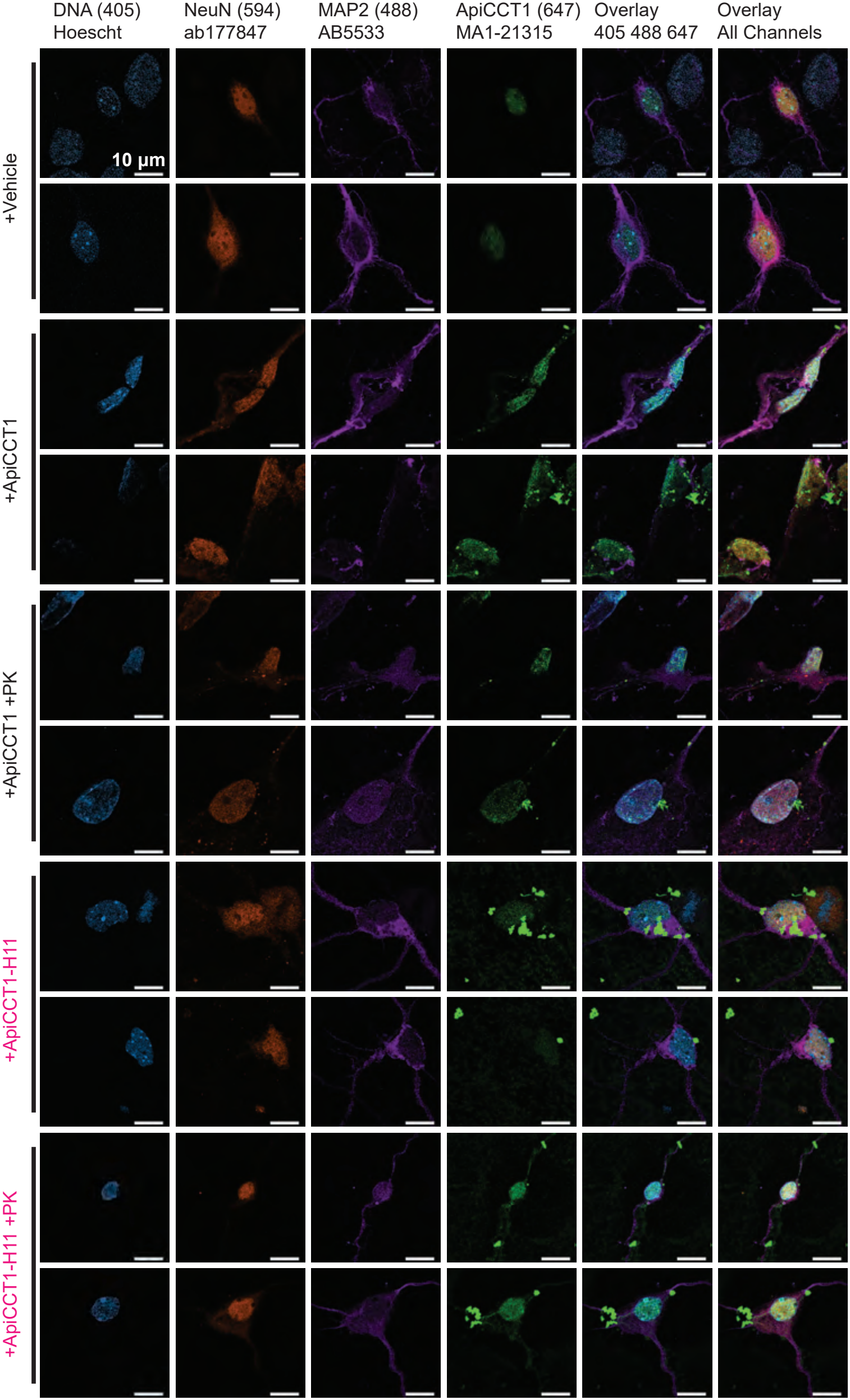
Internalization of ApiCCT1 constructs into primary neurons. Confocal images of fixed, immunostained primary neurons treated with ApiCCT1 or ApiCCT1-H11 (Supplementary Figure 5) or with ApiCCT1-PL or ApiCCT1-NβNAC (Supplementary Figure 6), each with and without proteinase K treatment of the medium, alongside a vehicle-only control. Channels are DNA (Hoechst), NeuN (ab177847), MAP2 (AB5533) and the His6 tag (MA1-21315), with two overlays. Neuronal identity was confirmed by NeuN and processes by MAP2. Proteinase K-resistant intracellular signal is present for all four constructs. Images were acquired with Airyscan 2. Scale bars, 10 µm. The vehicle-only rows define the level of anti-His background in the absence of delivered chaperone.

**Supplementary Figure 6.**
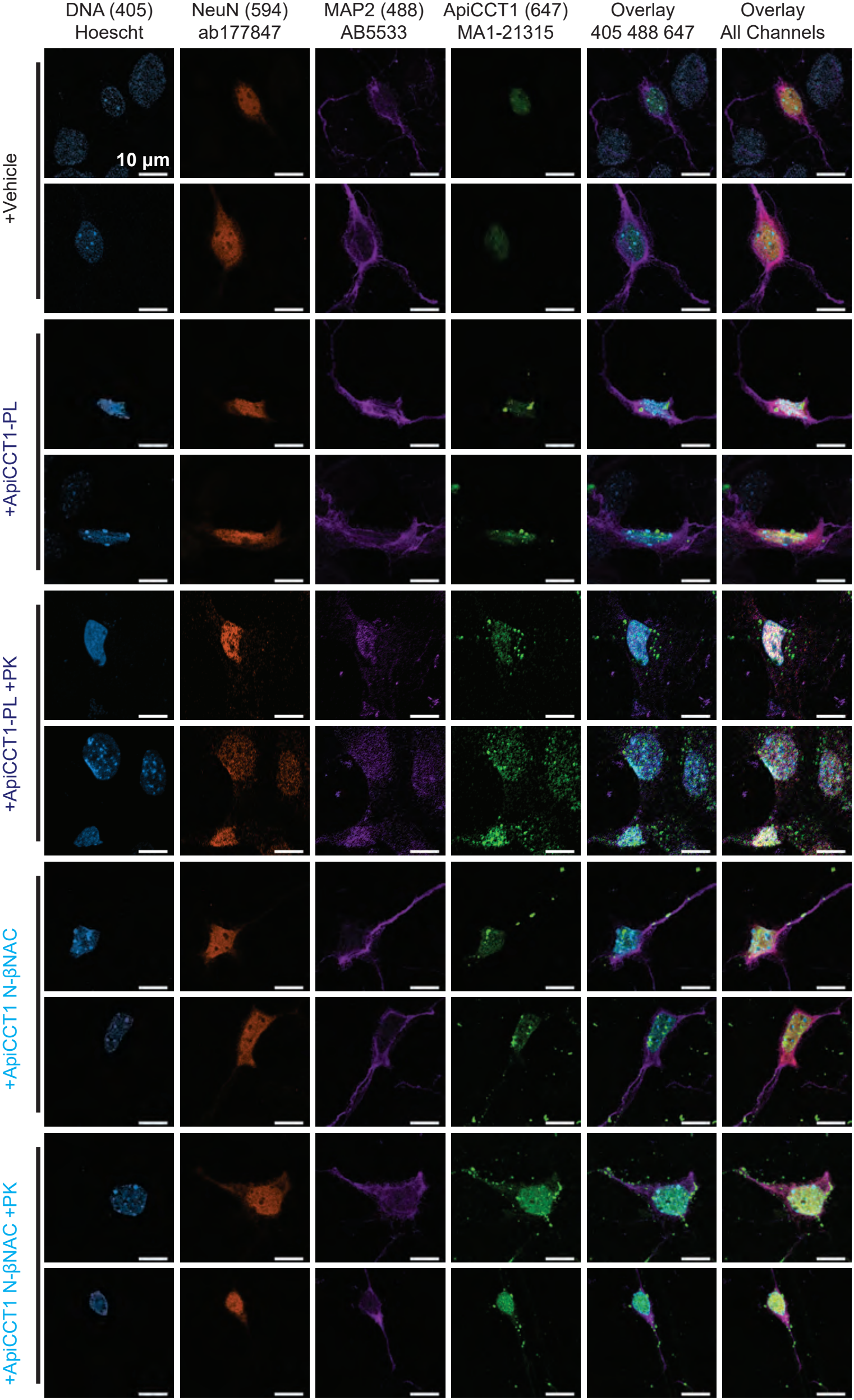
Internalization of ApiCCT1 constructs into primary neurons. Confocal images of fixed, immunostained primary neurons treated with ApiCCT1 or ApiCCT1-H11 (Supplementary Figure 5) or with ApiCCT1-PL or ApiCCT1-NβNAC (Supplementary Figure 6), each with and without proteinase K treatment of the medium, alongside a vehicle-only control. Channels are DNA (Hoechst), NeuN (ab177847), MAP2 (AB5533) and the His6 tag (MA1-21315), with two overlays. Neuronal identity was confirmed by NeuN and processes by MAP2. Proteinase K-resistant intracellular signal is present for all four constructs. Images were acquired with Airyscan 2. Scale bars, 10 µm. The vehicle-only rows define the level of anti-His background in the absence of delivered chaperone.

